# BLAIP: A transferable brain language model for atlas interpretation and prediction

**DOI:** 10.64898/2026.12.21.775946

**Authors:** Bei Hong, Jianing Zhang, Weiyang Wang, Mengdi Wang, Xiaoqun Wang

## Abstract

Large-scale brain cell atlases have revealed extensive cellular diversity across species, anatomical regions and life stages, yet translating this knowledge into transferable analytical models remains challenging. Building upon our previously established MAPbrain database and incorporating newly collected transcriptomic datasets, we constructed MAPbrain-126M, a comprehensive knowledge base of brain development and cellular diversity encompassing approximately 126 million cells from seven primate species. We further organized this knowledge into MAPbrain-corpus, comprising 1.28 million instruction-based examples linking gene expression, cellular identity, anatomical organization and developmental context across biological scales. Using this corpus, we developed BLAIP, a domain-adapted large language model that unifies instruction-guided prediction and cellular representation learning through supervised fine-tuning, reinforcement learning and hybrid training. BLAIP demonstrated robust cross-species transfer, produced embeddings preserving cellular identity and tissue organization, and outperformed benchmarked methods in spatial-domain and cell-cluster annotation. Task-specific adaptation further enabled integration across transcriptomic technologies and species, prediction of responses to unseen perturbation combinations, and modelling of perturbation-induced changes in lineage composition and cellular states. BLAIP established a framework for converting large-scale brain atlas knowledge into transferable predictive models for cellular identity, organization and state.

## Introduction

Brain cellular identity is shaped by the interplay between transcriptional programs, anatomical organization, developmental progression and evolutionary divergence^1,2^. Advances in single-cell and spatial transcriptomics have enabled systematic characterization of these relationships at atlas scale^3,4^. Large-scale resources, including the Brain Cell Atlas^5^, scBrainScope^6^, the BRAIN Initiative Cell Atlas Network (BICAN)^7^ and our previously established MAPbrain database^8^, have accumulated extensive knowledge of brain cellular diversity across species, regions and life stages. This growing body of biological knowledge provides opportunities to develop transferable computational models^9^ for investigating cellular diversity and dynamics throughout brain development.

Leveraging brain atlas knowledge for computational modelling requires accounting for both biological and technical heterogeneity^10^. During brain development, transcriptional programs change as progenitor populations differentiate and diversify, giving rise to cell populations with distinct molecular and regional identities^11^. These developmental processes exhibit both conserved and divergent features across species^12^. Meanwhile, transcriptomic technologies differ in gene coverage and spatial resolution^13^, and annotations across datasets vary in cellular granularity^14^ and anatomical nomenclature^15^. Computational models for brain transcriptomics should therefore capture shared molecular features across heterogeneous datasets while preserving biologically meaningful variation^16^ associated with species, anatomical location and developmental stage.

Single-cell foundation models have emerged as a promising approach for learning transferable representations from large-scale transcriptomics data^17^. Geneformer^18^, scGPT^19^ and scFoundation^20^ learn cellular and gene representations through large-scale expression-based pretraining, while UCE^21^ and TranscriptFormer^22^ extend transcriptomic modelling across species. Nicheformer^23^ jointly learns from dissociated and spatial transcriptomes, and BrainBeacon^24^ focuses on spatial representations of brain cells across species. Beyond gene-expression profiles, brain atlases contain hierarchical annotations of cellular identity, anatomical organization and developmental context^25^, providing complementary biological supervision for representation learning and context-aware prediction^26^.

Large language models (LLMs) offer a complementary approach to incorporating structured biological knowledge into transcriptomics modelling^27^. Recent approaches have demonstrated the feasibility of connecting transcriptomics profiles with language-based representations^28^. LangCell aligns cellular expression profiles with textual descriptions of cell identity^29^, while Cell2Sentence represents expression as ranked gene-name sequences for language-model prediction and generation^30^. C2S-Scale extends language-based cellular modelling to a broader range of analytical tasks^31^, and Cell-o1 combines reasoning distillation and reinforcement learning for joint cell-type annotation within batches^32^. These advances highlight the potential of language-based modelling to connect molecular observations with biological interpretations^33^. For brain transcriptomics, structured text provides a flexible interface for integrating molecular evidence from individual cells, cell populations and spatial neighbourhoods^34^ with hierarchical biological annotations. Domain-specific post-training of pretrained LLMs offers an opportunity to leverage this accumulated knowledge for both instruction-guided prediction and transferable cellular representation learning within a shared model^35^.

Here we present **BLAIP** (**B**rain **L**anguage model for **A**tlas **I**nterpretation and **P**rediction), a knowledge-driven, domain-adapted language model for multiscale interpretation and prediction of brain cell states. Building upon our previously established MAPbrain database, we systematically collected and harmonized brain transcriptomic datasets to construct MAPbrain-126M, a comprehensive knowledge base of brain development and cellular diversity comprising approximately 126 million cellular transcriptomic profiles from seven primate species, spanning more than 150 brain regions, 250 cell types and 18 sequencing technologies. By organizing these data within shared cellular, anatomical and developmental hierarchies, we established a structured biological knowledge framework that connects heterogeneous transcriptomic observations across species, technologies and life stages. From this resource, we constructed MAPbrain-corpus, comprising approximately 1.28 million instruction-based examples across ten biological tasks, that link expression features from individual cells, cell clusters and spatial neighbourhoods with contextual biological annotations. We adapted a pretrained language model through multistage post-training, combining supervised fine-tuning, reinforcement learning and hybrid supervised training to unify instruction-guided biological prediction and transferable cellular representations within a shared model. BLAIP achieved superior performance across evaluated spatial-domain and cell-type annotation benchmarks, demonstrated cross-species transferability and generated biologically informative embeddings that preserved cellular identity and tissue organization. Task-specific adaptation further extended its capabilities to integration across transcriptomic technologies and species, prediction of responses to unseen genetic perturbations, and modelling of perturbation-induced changes in lineage composition and cell states. Together, BLAIP establishes a framework for transforming accumulated brain atlas knowledge into transferable predictive and representational capabilities, providing a unified and extensible approach for investigating brain cellular identity, spatial organization and developmental dynamics.

## Results

### 1. Construction of brain transcriptomic knowledge base and domain-adapted language model

To leverage the biological knowledge accumulated in brain transcriptomic atlases, we established a knowledge-driven modelling framework comprising three interconnected components: MAPbrain-126M, a harmonized brain transcriptomic knowledge base; MAPbrain-corpus, a structured multitask training corpus; and BLAIP, a domain-adapted large language model for brain transcriptomic analysis. This framework connects large-scale brain atlas curation and hierarchical biological annotations with task-oriented knowledge representation and language-model post-training (Fig. 1).

**Fig. 1.**
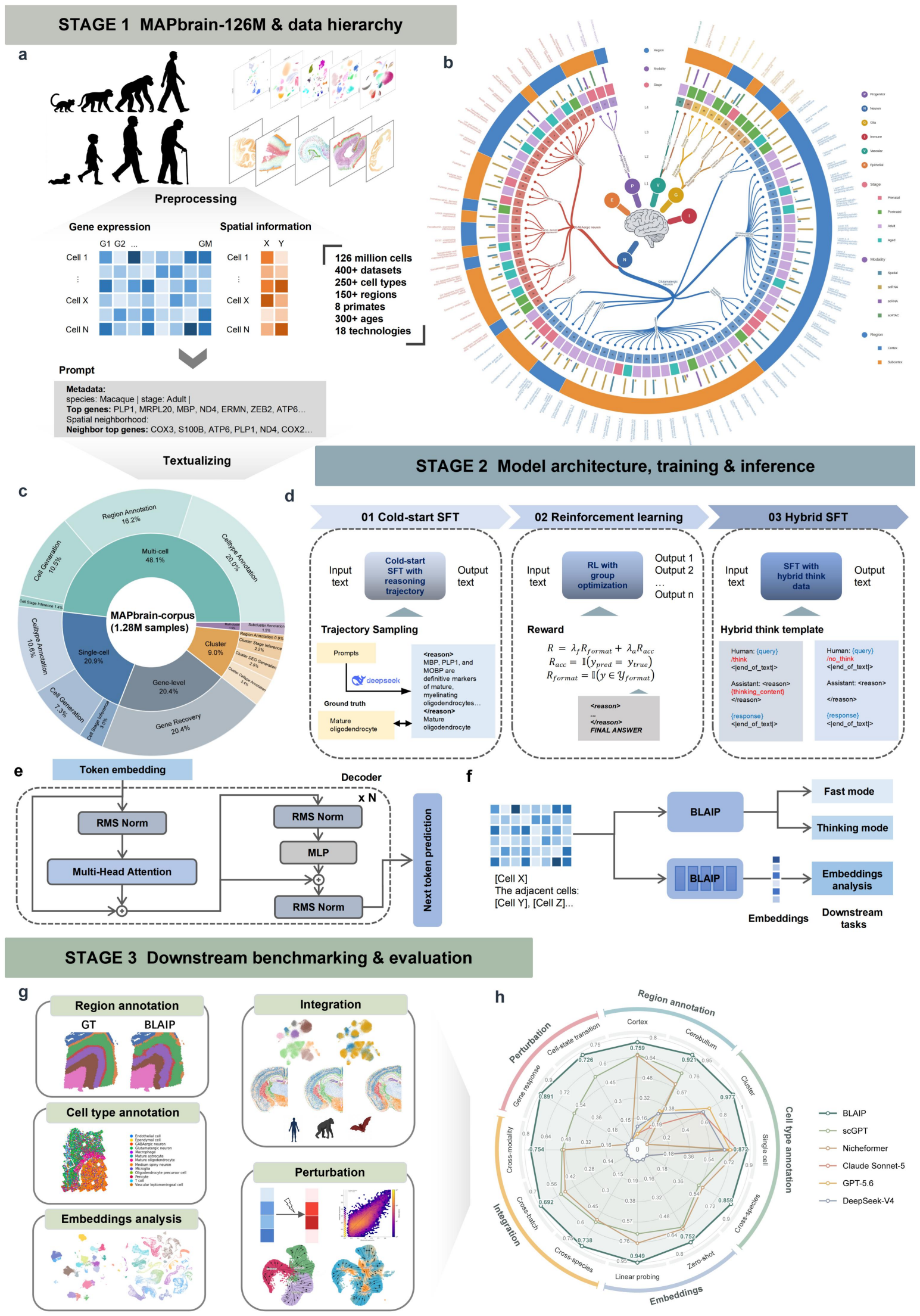
Data resources, post-training and analysis framework of BLAIP. a, Construction of MAPbrain-126M from primate brain single-cell RNA-sequencing and spatial transcriptomic studies. The resource comprises approximately 126 million cells from more than 400 datasets, spanning seven primate species, over 250 cell types, more than 150 brain regions, more than 300 sampled ages and 18 technologies. Expression profiles, metadata and spatial-neighbourhood information are converted into structured text. b, Hierarchical organization of cell identities, life stages, measurement modalities and anatomical regions. c, Composition of MAPbrain-corpus, comprising approximately 1.28 million training examples across single-cell, cluster, multicell context and gene-level tasks. d, Three-stage post-training workflow. Cold-start supervised fine-tuning (SFT) uses reasoning responses distilled from a teacher model and filtered for agreement with reference answers. Reinforcement learning combines rewards for format compliance and answer correctness. Hybrid SFT incorporates responses with and without explicit reasoning, selected through /think and /no_think instructions. e, Decoder-only Transformer architecture, including token embeddings, RMSNorm, attention, MLP modules and next-token prediction. f, Inference and representation extraction. Fast mode returns direct answers, thinking mode generates reasoning text before the answer, and embedding mode extracts cell representations for downstream analysis. Spatial inputs can include information from neighbouring cells. g, Downstream applications: spatial-domain annotation, cell-type annotation, embedding analysis, data integration and perturbation prediction. h, Benchmark performance of BLAIP and comparator models. Spokes denote the indicated annotation, embedding, integration and perturbation tasks or evaluation settings.

Building upon our previously published MAPbrain database^8^, we systematically collected and integrated more than 400 datasets from 75 studies and atlas resources to construct MAPbrain-126M (Supplementary Table 1). This resource comprises approximately 126 million cellular transcriptomic profiles from seven primate species, generated using 18 transcriptomic technologies and spanning more than 150 brain regions and 300 sampled ages across four life stages: prenatal, postnatal, adult and aged (Fig. 1a). To reconcile differences in terminology and annotation granularity across studies, we harmonized cell-type annotations, anatomical nomenclature and developmental metadata across newly collected datasets, while retaining their original study-specific annotations. Cellular identities were organized into a four-level taxonomy encompassing seven major cell classes and more than 250 cell types, alongside a five-level anatomical hierarchy and standardized life-stage annotations (Fig. 1b). This reference-based harmonization established a consistent biological framework for relating transcriptomic profiles across species, anatomical regions, developmental stages and measurement technologies. The resulting MAPbrain-126M thus constitutes a structured knowledge base that integrates molecular profiles with hierarchical biological annotations for comparative and developmental brain transcriptomic modelling.

We next constructed MAPbrain-corpus to translate this biological knowledge into instruction-based training examples. From a curated subset of MAPbrain-126M, we represented individual cells using highly expressed genes, cell populations using differentially expressed gene signatures, and spatial neighbourhoods using local transcriptional features. These molecular representations were integrated with biological annotations and organized into ten instruction-based tasks encompassing cellular identity, anatomical localization, developmental stage and gene-related prediction or recovery. Multiple instruction formulations were introduced to increase linguistic diversity during training. The resulting MAPbrain-corpus comprises approximately 1.28 million examples spanning single-cell, multi-cell, cluster, multi-cluster and gene-level inputs (Fig. 1c). This structured representation provides a unified training interface for learning relationships between molecular features and biological annotations across analytical scales.

Using MAPbrain-corpus, we adapted the pretrained Llama 3.1 8B Base model^36^ through three successive stages of domain-specific post-training (Fig. 1d-e). First, we sampled 20,000 task prompts and generated candidate reasoning responses using a teacher language model. Filtering based on prediction correctness and task difficulty yielded approximately 33,800 examples for cold-start supervised fine-tuning (SFT). Second, we applied reinforcement learning using Group Sequence Policy Optimization (GSPO)^37^, with rewards based on prediction correctness and output-format compliance. Third, hybrid SFT combined direct-answer and explicit-reasoning responses, enabling flexible instruction-guided inference within a shared model backbone. Ablation experiments demonstrated the effectiveness of our three-stage post-training strategy, with successive stages improving both annotation performance and the preservation of biological structure in cell embeddings (Fig. S6).

The resulting BLAIP supports both instruction-guided biological prediction and cellular representation learning (Fig. 1f). For prediction tasks, fast mode directly generates biological labels, whereas thinking mode produces intermediate reasoning text before returning the final prediction. For representation-based analyses, task-conditioned embeddings are extracted from the final hidden layer through last-token pooling. These embeddings can be used directly for downstream analyses or further adapted through lightweight projection modules and task-specific decoders.

To benchmark the analytical capabilities of BLAIP, we established a comprehensive evaluation framework encompassing spatial-domain annotation, cell-type identification, zero-shot cellular representation learning, cross-dataset integration and in silico perturbation-response prediction (Fig. 1g-h). Several ablation experiments demonstrate the benefits of BLAIP’s strategies for spatial input representation and embedding extraction, with spatial-neighbourhood information improving spatial-domain annotation and last-token pooling yielding embeddings that better preserved biological structure (Figs. S1d, Figs. S3a). Together, these benchmarks establish BLAIP as a unified framework that combines accurate instruction-guided annotation with transferable cell representations within a shared language-model backbone, supporting brain transcriptomic analysis across species, technologies and analytical scales.

### 2. Instruction-guided spatial annotation recovers brain tissue architecture

We first evaluated whether BLAIP could related resolved transcriptomic profiles to anatomically defined brain structures. For each spatial location, highly expressed genes and expression features of its surrounding neighbourhood were represented as structured text. BLAIP directly predicted an anatomical domain label in response to task-specific instructions, without requiring user-provided reference annotations, intermediate clustering or subsequent manual annotation (Fig. 2a). We benchmarked this capability using marmoset cerebellar sections profiled by Stereo-seq^38^ and 12 human dorsolateral prefrontal cortex (DLPFC) sections profiled by 10X Visium^39^, representing distinct brain architecture and spatial transcriptomics technologies.

**Fig. 2.**
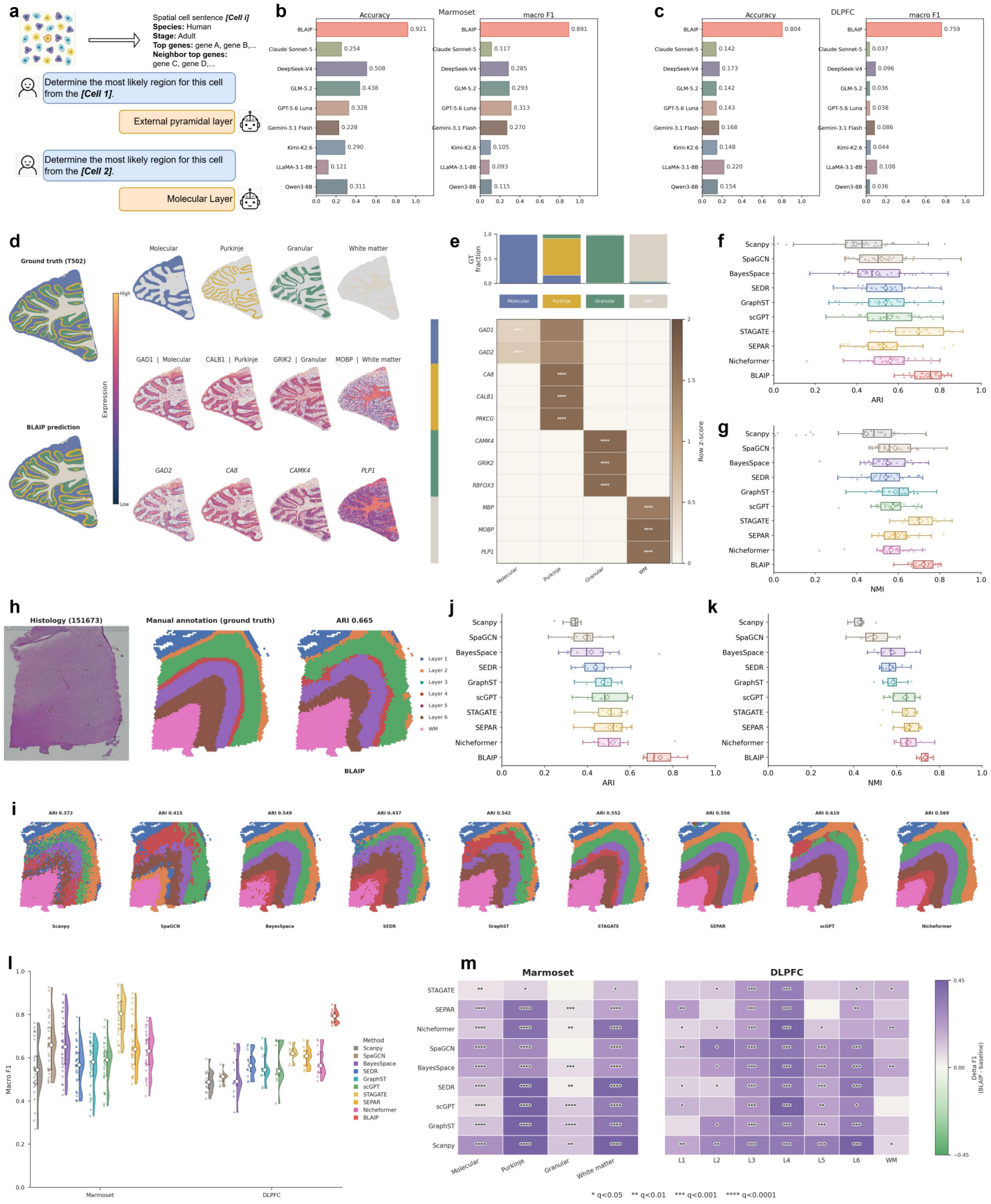
Spatial-domain annotation in marmoset cerebellum and human prefrontal cortex. a, Direct annotation using a task instruction, highly expressed genes and expression information from neighbouring cells. b,c, Accuracy and macro-F1 for BLAIP and general-purpose language models in representative sections from the marmoset cerebellum Stereo-seq dataset (T502, b) and the human DLPFC Visium dataset (151673, c). General-purpose models receive candidate domain labels. d, Reference annotation and BLAIP prediction for cerebellar section T502, separate maps of the molecular layer, Purkinje cell layer, granular layer and white matter, and spatial expression of selected markers. e, Composition of reference labels within predicted cerebellar domains (top) and row-standardized expression of selected markers across domains (bottom). For each marker, expression in its predicted target domain was compared with expression at all remaining spatial locations in section T502 using a one-sided Mann-Whitney U test, with BH correction across the marker tests for this section. f,g, Adjusted Rand index (ARI; f) and normalized mutual information (NMI; g) across 32 cerebellar sections. Each point represents one section. h, Histology, manual annotation and BLAIP prediction for DLPFC section 151673, comprising cortical layers 1–6 and white matter. The ARI for the prediction is indicated. i, Comparator predictions for the same DLPFC section, with their ARI values. j,k, ARI (j) and NMI (k) across 12 DLPFC sections from three donors. Each point represents one section. l, Violin plots of macro-F1 across marmoset cerebellar sections (n = 32) and DLPFC sections (n = 12). m, Domain-specific F1 differences between BLAIP and each comparator in marmoset cerebellum (left) and DLPFC (right). Positive values favour BLAIP. Scores were paired by section within each domain and dataset and compared using one-sided Wilcoxon signed-rank tests (higher F1 for BLAIP). BH correction was applied jointly across all domain-by-method comparisons in both datasets; WM, white matter.

To access the performance of domain-adaption language modelling, we first compared BLAIP with general-purpose LLMs using representative sections from marmoset cerebellum (T502) and human DLPFC (151673). Despite providing general-purpose LLMs with candidate domain labels, BLAIP achieved the highest accuracy and macro-averaged F1 (macro-F1) on both sections, reaching 0.921 and 0.891 in the cerebellum and 0.804 and 0.759 in the DLPFC, respectively (Fig. 2b-c). These results highlight the utility of brain-specific post-training for fine-grained anatomical-domain annotation.

We next benchmarked BLAIP against single-cell foundation models and specialized spatial-domain identification methods across all 32 marmoset cerebellar sections. BLAIP achieved the highest overall adjusted Rand index (ARI), normalized mutual information (NMI) and macro-F1 among evaluated methods, with a mean accuracy of 0.88 and a mean macro-F1 of 0.85 compared with 0.79 for the second-best method, STAGATE (Fig. 2f-g,l, Fig. S1c). BLAIP accurately delineated the molecular layer, Purkinje layer, granular layer and white matter, closely recapitulated the reference annotations. The predicted anatomical domains were supported by established molecular signatures, including *CALB1* and *CA8* in the Purkinje cell layer, *GRIK2* and *CAMK4* in the granular layer, and *MBP*, *MOBP*, and *PLP1* in the white matter, with significant differential expression across layers (Fig. 2d,e). Layer-specific evaluations further revealed superior annotation performance in the Purkinje cell layer and white matter (Fig. 2m). Consistent anatomical assignments across sections demonstrated the ability of BLAIP to recover cerebellar laminar organization (Fig. S1a).

We further evaluated whether this approach could resolve the more complex laminar organization of the human cortex. Across 12 DLPFC sections comprising six layers and white matter, BLAIP achieved the highest overall ARI, NMI and macro-F1 among benchmarked methods. Its mean macro-F1 reached 0.79, representing a 27.4% relative improvement over the second-best method, SEPAR (macro-F1 = 0.62; Fig. 2j-l). BLAIP achieved a mean annotation accuracy of 0.85 (Fig. S1c). BLAIP predictions closely matched the reference anatomical annotations, including the delineation of cortical layer 4 in section 151673 (ARI = 0.665; Fig. 2h-i). Layer-specific comparison further revealed higher F1 score in cortical layers 3 and 4 than benchmark methods, with consistent laminar organization across sections (Fig. 2m).

To examine the contributions of domain-specific post-training and spatial context, we evaluated annotation performance across successive training stages and input configurations. Across the 32 marmoset cerebellar sections, mean ARI increased from 0.217 after cold-start supervised fine-tuning (SFT) to 0.474 after reinforcement learning (GSPO) and 0.739 after hybrid SFT, accompanied by improvements in NMI, accuracy and macro-F1 (Fig. S6a). Removing neighborhood transcriptomic features significantly reduced annotation performance across all four metrics, supporting the contribution of local transcriptional context to spatial-domain annotation (Fig. S1d).

Collectively, these results demonstrate that BLAIP can directly associate spatial transcriptomic profiles with biological interpretable anatomical domains, recovering brain tissue architecture across distinct anatomical regions, species and measurement technologies.

### 3. Transferable cell-type annotation across analytical scales, modalities and species

Having established the ability of BLAIP to associate spatial transcriptomic profiles with anatomical structure, we next investigate whether the biological knowledge acquired during domain-specific post-training could support cell-type annotation with a unified instruction-guided framework. BLAIP supports both single-cell and cluster annotation across analytical scales, transcriptomic modalities and species. Individual cells are represented by highly expressed genes and optional spatial-neighborhood information, whereas cell clusters are described by differentially expressed genes and contextual metadata. Given these molecular feature and task-specific instructions, BLAIP directly cell-type identities. We evaluated its annotation capabilities through zero-shot inference without target-dataset adaptation and parameter-efficient fine-tuning using low-rank adaptation (LoRA) with labelled examples (Fig. 3a-b).

**Fig. 3.**
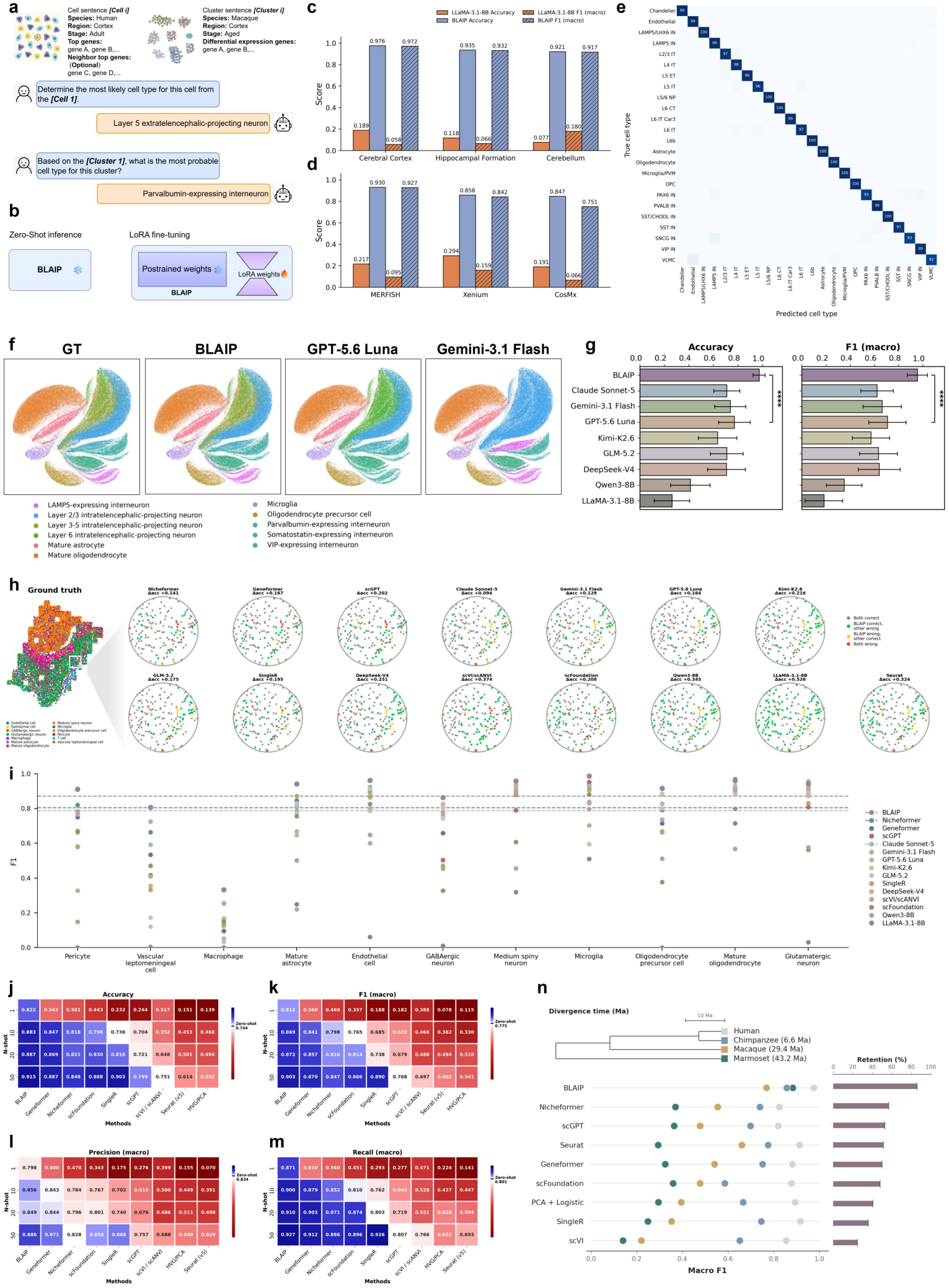
Cell-type annotation across resolutions, technologies and species. a, Single-cell and cluster annotation workflows using highly expressed genes or cluster-level differentially expressed genes, respectively, with contextual metadata and optional spatial information. b, Zero-shot inference and supervised fine-tuning through low-rank adaptation (LoRA). c,d, Accuracy and macro-F1 for BLAIP and Llama 3.1 8B Instruct on three snRNA-seq datasets (cerebral cortex, hippocampal formation and cerebellum, c) and three spatial transcriptomic datasets (MERFISH, Xenium and CosMx, from left to right, d). e, Confusion matrix for cell-type annotation in the human cerebral cortex snRNA-seq dataset. Rows and columns denote reference and predicted identities, respectively; diagonal values indicate the percentage of cells assigned correctly. f, UMAP visualizations of reference labels and zero-shot cluster annotations by BLAIP, GPT-5.6 Luna and Gemini-3.1 Flash in the human ALS multiome RNA dataset. g, Accuracy and macro-F1 for cluster annotation by BLAIP and general-purpose language models in the human ALS multiome RNA dataset. Bars and error bars indicate means ± s.d. Brackets compare BLAIP with GPT-5.6 Luna using two-sided Wilcoxon signed-rank tests paired across batch (n = 79). h, Reference cell types and local spatial comparisons in the mouse ageing MERFISH dataset. Prediction maps distinguish correct and incorrect assignments as indicated in the key. BLAIP was fine-tuned by LoRA using 20 labelled cells per type. Supervised comparators used the same number of labels per type, and general-purpose language models received no task-specific fine-tuning. Above each map, Δacc denotes the difference in accuracy between BLAIP and the comparator (BLAIP minus comparator). i, Cell-type-specific F1 across eleven cell types. Colours denote methods; dashed horizontal lines indicate aggregate performance for the highlighted methods. j–m, Few-shot single-cell annotation in the human ALS multiome RNA dataset using 1, 10, 30 or 50 labelled cells per type. Heatmaps show accuracy (j), macro-F1 (k), macro-precision (l) and macro-recall (m). BLAIP zero-shot scores are indicated alongside. n, Cross-species annotation using the four-primate cerebellum snRNA-seq dataset after adaptation on human cells. The phylogeny shows divergence times from humans. Points indicate species-specific macro-F1; bars indicate retention relative to human performance, averaged across chimpanzees, macaques and marmosets with weights proportional to divergence time.

We first assessed zero-shot cell-type annotation across six in-distribution datasets, including three single-nucleus transcriptomic datasets from the cerebral cortex^40^, hippocampal formation^41^ and cerebellum^38^, and three spatial transcriptomic datasets from the cerebral cortex generated by MERFISH^42^, Xenium^43^ and CosMx^44^. Across all six datasets, BLAIP substantially outperformed the baseline, the Llama 3.1 8B Instruct, which had not undergone brain-specific post-training. Specifically, BLAIP achieved accuracies of 0.921-0.976 and macro-F1 scores of 0.917-0.972 on single-nucleus transcriptomic datasets, and accuracies of 0.847-0.930 and macro-F1 scores of 0.751-0.927 on spatial datasets (Fig. 3c-d). Confusion matrix analysis of the human S1 snRNA-seq dataset further showed that BLAIP accurately distinguished closely related neuronal subtypes alongside major non-neuronal populations (Fig. 3e). Ablation experiments across revealed progressive improvement across all evaluation metrices throughout the three post-training stages (Fig. S6b-c). In contrast to spatial-domain annotation, incorporating transcriptional features from neighbouring cells did not significantly improve cell-type annotation accuracy (Fig. S2a), suggesting the molecular features intrinsic to individual cells provide sufficient information for cell-type identification in these datasets.

We next investigated whether BLAIP could identify cellular identities from cluster-level transcriptional signatures. Using the human amyotrophic lateral sclerosis (ALS) multiome RNA dataset^45^, we compared BLAIP with general-purpose LLMs under identical cluster prompts. BLAIP achieved both accuracy and macro-F1 above 0.950, substantially outperforming all evaluated general-purpose LLMs, including the second-best model, GPT-5.6 Luna, which scored below 0.80 on both metrices (Fig. 3f-g). BLAIP predictions closely matched reference annotations, whereas general-purpose LLMs exhibited difficulties in distinguishing transcriptionally related neuronal subtypes. For example, GPT-5.6 Luna misclassified a subset of *LAMP5*-expressing interneurons as somatostatin (*SST*)-expressing interneurons, whereas Gemini failed to distinguish layer 3-5 and layer 6 intratelencephalic-projecting neurons (Fig. 3f-g, Fig. S2b). Furthermore, thinking mode inference improve cluster-level annotation and generated explanations linking input genes signatures to predicted cell identities (Fig.S7). These results demonstrate that BLAIP can leverage domain-specific biological knowledge to interpret molecular signature at both individual-cell and cell-population levels.

Given that domain-specific post-training was based on primate brain transcriptomic data, we next assessed whether the acquired biological knowledge could facilitate annotation in non-primate species. We benchmarked BLAIP on the mouse ageing MERFISH dataset^46^ against general-purpose LLMs, single-cell foundation models, and conventional annotation methods. BLAIP was adapted by LoRA with 20 labelled cells per type, while supervised comparator methods were fitted using the same label budget and general-purpose-LLMs were evaluated without task-specific fine-tuning. BLAIP achieved the highest accuracy and ranked first in F1 score for nine of the eleven cell types. Its macro-F1 reached 0.872, representing an 8.2% relative improvement over the second-best method, Nicheformer (macro-F1 = 0.806; Fig. 3h-i, Fig. S2c-d). These results indicate that the biological knowledge acquired from primate atlases can facilitate cell-type annotation in evolutionary distant species with limited labelled examples.

To further examine the data efficiency of model adaptation, we evaluated few-shot cell-type annotation using the human ALS multiome RNA dataset, with using 1, 10, 30, or 50 labelled cells per cell type. Remarkably, with only one labelled cell per cell type, BLAIP achieved an accuracy 0.822 and a macro-F1 of 0.812. Increasing the number of labelled examples to 50 per cell type further improved accuracy and macro-F1 to 0.915 and 0.903, respectively. BLAIP maintained strong performance across accuracy, macro-F1, macro-precision and macro-recall under limited-label conditions, whereas comparator methods generally required more labelled examples to achieve comparable performance (Fig. 3j-m). These findings highlight the ability of BLAIP to adapt its acquired biological knowledge to new annotation tasks with limited supervision.

Finally, we evaluated the transferability of cell-type annotation cross-species using a comparative cerebellar snRNA-seq dataset comprising humans, chimpanzees, rhesus macaques and marmosets^47^. Each method was fine-tuned using only human cells and subsequently evaluated on cells from the remaining these species. Although annotation performance generally declined with increasing evolutionary distance, BLAIP exhibited greater retention of annotation performance across species than the benchmarked methods. In the weighted cross-species assessment, BLAIP retained approximately 86% of its performance on human cells, compared with 57% for the second-best method, Nicheformer. This difference of 29 percentage points demonstrates BLAIP’s greater robustness in transferring cell-type predictions across primate species (Fig. 3n, Fig. S2e).

Collectively, these results show that BLAIP captures conserved molecular features of cellular identity that facilitate annotation transfer across evolutionarily divergent primate species.

### 4. BLAIP learns biologically informative and transferable cell representations

Beyond instruction-guided biological prediction, we next investigated whether BLAIP could generate cellular representations that capture biologically meaningful transcriptional variation and support downstream analysis. We extracted task-conditioned fixed-dimensional embeddings from BLAIP’s final hidden layer via last-token pooling, and evaluated their biological structure and transferability across developmental stages, tissues, and species using zero-shot embeddings and linear probing with the BLAIP backbone frozen (Fig. 4a).

**Fig. 4.**
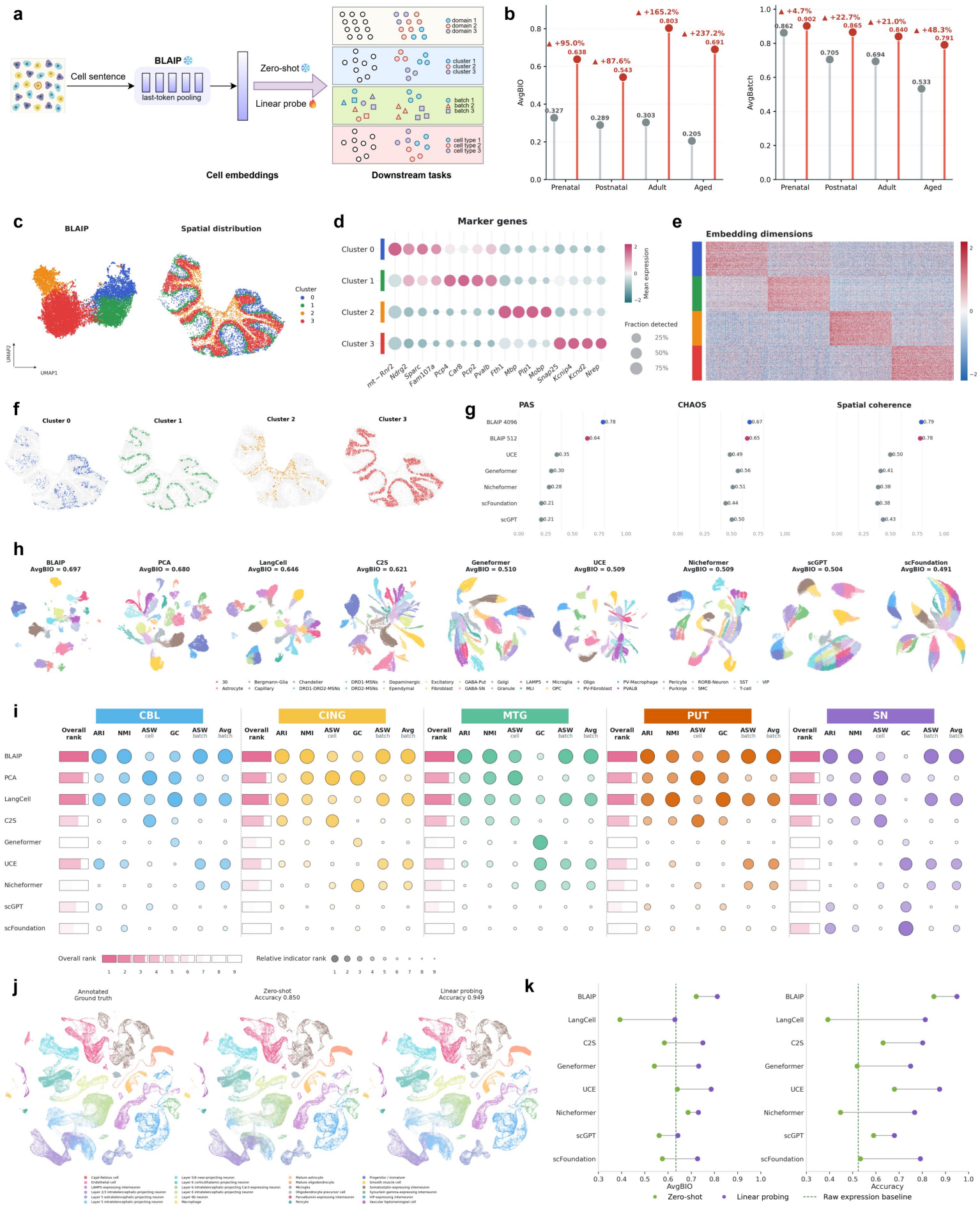
Zero-shot embeddings preserve cell identity and spatial organization. a, Extraction of cell embeddings by last-token pooling for zero-shot analysis or classification using a trained linear probe. b, Scores for biological conservation (AvgBIO) and batch correction (AvgBatch) for BLAIP and Llama 3.1 8B Instruct in the macaque developing hypothalamus scRNA-seq, macaque developmental brain RNA, human hippocampus snRNA-seq and human AD resilience snRNA-seq datasets, representing prenatal, postnatal, adult and aged stages, respectively. Llama 3.1 8B Instruct is the general instruction-tuned comparator; BLAIP was initialized from Llama 3.1 8B Base. c, UMAP and spatial maps of four k-means clusters derived from zero-shot BLAIP embeddings in mouse cerebellum Slide-seqV2 data. d, Marker-gene expression across the four clusters. Dot size denotes the fraction of beads with detected expression; colour denotes expression level. e, Embedding heatmap, with beads grouped by cluster and embedding dimensions along the horizontal axis. f, Separate spatial maps of clusters 0-3 obtained after compressing BLAIP embeddings to 512 dimensions. g, Evaluation of spatial structure using the original 4,096-dimensional and compressed 512-dimensional embeddings and comparator representations using PAS, CHAOS and spatial coherence. h, UMAPs of zero-shot representations in the human PD snRNA-seq dataset, coloured by cell type. i, Representation quality in the cerebellum (CBL), cingulate cortex (CING), middle temporal gyrus (MTG), putamen (PUT) and substantia nigra (SN). Bubble size indicates relative rank for each biological-conservation or batch-mixing measure; bars summarize overall rank. ARI, adjusted Rand index; NMI, normalized mutual information; ASW, average silhouette width; GC, graph connectivity. j, Reference cell identities, zero-shot predictions and linear-probe predictions in the mouse MOp scRNA-seq dataset. k, AvgBIO and accuracy of zero-shot embeddings and after linear probing. Dashed lines denote the baseline derived from the original expression matrix.

We first examined whether domain-specific post-training improved the biological information captured by cellular embeddings. We compared BLAIP with Llama 3.1 8B Instruct across four in-distribution datasets representing prenatal, postnatal, adult and aged stages: macaque developing hypothalamus scRNA-seq^48^, macaque developmental brain RNA^49^, human hippocampus snRNA-seq^50^ and human Alzheimer’s disease (AD) snRNA-seq^51^, respectively. BLAIP consistently achieved higher biological conservation (AvgBIO) and batch correction (AvgBatch) scores across all four datasets. Specifically, BLAIP achieved AvgBIO scores of 0.638, 0.543, 0.803 and 0.691, compared with 0.327, 0.289, 0.303 and 0.205 for Llama 3.1 8B instruct, respectively (Fig. 4b). Ablations experiment further revealed progressive improvement in biological conservation across the three post-training stages (Fig. S6d and Fig. S4). Last-token pooling sole outperformed mean-token pooling in preserving biological information (Fig.3a). These results indicate that domain-specific post-training improve the ability of language-model representations to capture biological meaningful variation across different stages of brain development and ageing.

We next investigate whether BLAIP embeddings could preserve spatial tissue organization without directly predicting anatomical labels. Using the mouse cerebellum Slide-seqV2 data^52^, we performed k-means clustering on zero-shot BLAIP embeddings. The resulting four clusters exhibited distinct spatial distributions corresponding to the molecular layer, Purkinje cell layer, granular layer and white matter. These spatial domains were supported by characteristic molecular signatures, including *Pcp2* and *Car8* in the Purkinje-associated domain and *Mbp* and *Plp1* in white matter. Embedding heatmap further showed distinct representation patterns across anatomical domains and similarities among spatial locations within each domain (Fig. 4c-e). To access the robustness of these representations to dimensionality reduction, we reduced the embedding dimension from 4,096 to 512. Although PAS, CHAOS and spatial coherence scores shifted from 0.78, 0.67 and 0.79 to 0.64, 0.65 and 0.78, respectively, BLAIP retained recognizable anatomical domains and outperformed the evaluated single-cell foundation models in spatial metrices (Fig. 4f-g, Fig. S3b-c). These findings demonstrate that BLAIP embeddings capture spatially organized molecular variation beyond explicit anatomical-label prediction.

We further evaluated zero-shot representations across multiple brain regions in the human Parkinson’s disease (PD) snRNA-seq dataset^53^. BLAIP embeddings formed clear cell-type clusters in uniform manifold approximation and projection (UMAP)^54^ and achieved a higher AvgBIO (0.697) than PCA (0.680), LangCell (0.646) and other foundation models. Across the cerebellum (CBL), cingulate cortex (CING), middle temporal gyrus (MTG), putamen (PUT) and substantia nigra (SN), BLAIP ranked first overall in every region while balancing cell-type separation and batch mixing (Fig. 4h-i). To test how readily cell-type information could be decoded from these representations, we performed linear probing by training linear classifiers on frozen embeddings. Under linear probing, BLAIP achieved an AvgBIO of 0.832, compared with 0.697 in the zero-shot setting, and surpassed all comparator models (Fig. S3d-e).

Finally, we examined whether cellular representations learned from primate data could be transferred to non-primate species, using the mouse primary motor cortex (MOp) scRNA-seq dataset^55^. A linear classifier trained directly on expression profiles outperformed the zero-shot predictions of most foundation models. BLAIP achieved a zero-shot cell-type accuracy of 0.850, exceeding the second-best method, UCE (0.679), by 25% in relative terms. Applying a linear probe to the frozen representations further increased accuracy from 0.850 to 0.949, the highest among the evaluated models (Fig. 4j-k, Fig. S3f). This improvement shows that BLAIP’s representations retain cell-identity information across non-primate species and make it readily accessible to a simple linear classifier.

Together, these results demonstrate that BLAIP learns transferable cell representations that preserve cell identity and tissue organization across species and transcriptomic technologies, providing a common foundation for downstream biological analysis.

### 5. BLAIP enables integration across modalities, platforms and species while preserving biological heterogeneity

Having established the utility of frozen BLAIP embeddings, we next evaluated whether their representation could support integration across heterogeneous datasets while preserving biological meaningful variation. To this end, we kept BLAIP frozen, extracted cell embeddings and trained a lightweight multilayer perception (MLP) on the extracted cell embeddings using a contrastive learning objective to align representations across data sources (Fig. 5a-b).

**Fig. 5.**
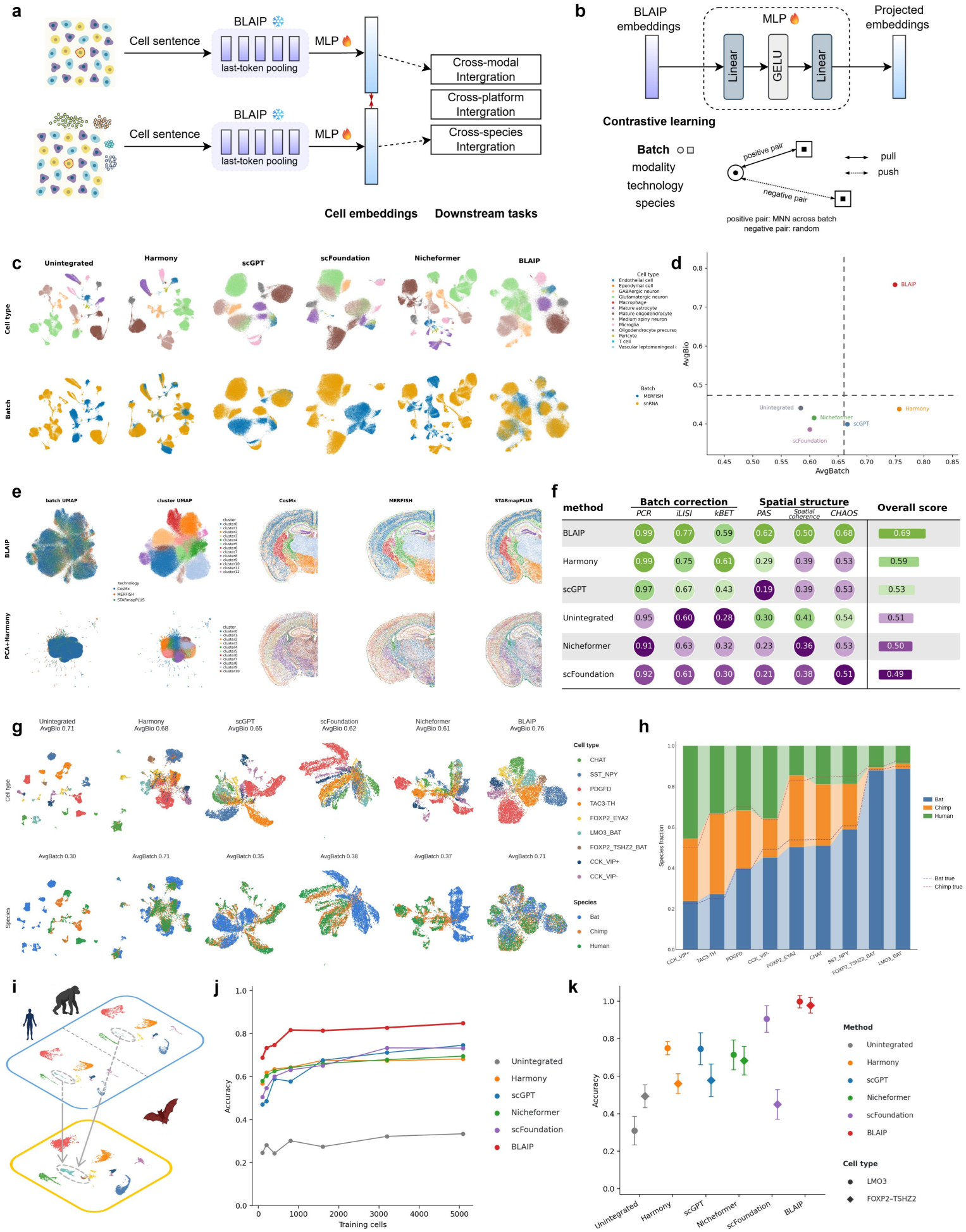
Integration across transcriptomic assays, spatial platforms and species. a, Integration workflow using frozen BLAIP embeddings and a trainable MLP projection. b, Projection architecture and contrastive learning. Positive pairs are defined by cross-batch mutual nearest neighbours in the BLAIP embedding space, and negative pairs are sampled randomly from the anchor’s batch. Training brings the representations of positive pairs together and separates those of negative pairs. c, UMAPs of the mouse ageing MERFISH and mouse ageing snRNA-seq datasets before and after integration, coloured by cell type (top) and assay (bottom). d, Integration performance measured by AvgBatch and AvgBIO; dashed lines show the indicated reference levels. e, Integration of mouse hemibrain CosMx, mouse hemibrain MERFISH and mouse hemibrain STARmap PLUS data using the BLAIP projection or Harmony. UMAPs show batch and cluster assignments; spatial maps show clusters within each platform. f, Batch correction (PCR, iLISI and kBET), spatial conservation (PAS, spatial coherence and CHAOS) and overall scores for cross-platform integration. PCR, principal component regression; iLISI, integration local inverse Simpson’s index; kBET, k-nearest-neighbour batch-effect test. g, Integration of the striatal interneuron snRNA-seq dataset from humans, chimpanzees and bats. UMAPs show subtype (top) and species (bottom), with AvgBIO and AvgBatch reported for each method. The dataset includes the bat-specific *LMO3* and *FOXP2_TSHZ2* interneuron subtypes. h, Species composition within each subtype after BLAIP integration. Colours denote bat, chimpanzee and human cells; dashed lines indicate the cumulative reference proportions. i, Schematic of cross-species subtype classification and transfer. j, Classification accuracy across training-set sizes for BLAIP and comparator representations. k, Classification accuracy for the bat-specific *LMO3* and *FOXP2_TSHZ2* interneuron subtypes, distinguished by circles and diamonds, respectively. Colours denote methods; points show means, and error bars indicate s.d.

We first evaluated cross-modal integration using the mouse ageing MERFISH and snRNA-seq datasets of the ageing mouse brain^46^. UMAP visualizations showed that BLAIP aligned cells across two modalities while preserving cell-type structure more effectively than comparator foundation models. Quantitatively, BLAIP achieved the highest biological conservation score (AvgBIO), with a batch correction score (AvgBatch) only slightly below that of Harmony, resulting in a substantially higher overall integration score than those of other foundation models (Fig. 5c-d). Notably, BLAIP was the only evaluated approach that maintained its AvgBIO relative to the unintegrated baseline, indicating that cross-modal alignment was achieved without compromising the measured biological structures.

We next examined whether BLAIP could reconcile technological differences across spatial transcriptomic platforms using mouse hemibrain datasets generated by MERFISH^56^, STARmap PLUS^57^ and CosMx. In the absence of a unified cell-type annotation across datasets, we assessed evaluated batch correction using PCR, iLISI and kBET, and spatial-structure preservation using PAS, spatial coherence and CHAOS. BLAIP achieved the highest overall score of 0.69, followed by Harmony at 0.59. Mapping the integrated clusters back to their original spatial coordinates revealed that BLAIP preserved more clearly delineated spatial domains and more consistent anatomical organization across sections, whereas Harmony produced clusters with less distinct spatial boundaries (Fig. 5e-f). These results suggest that BLAIP can mitigate platform-associated variation while retaining tissue-level spatial organization.

Cross-species presents an additional challenge, as interspecies transcriptional differences may reflect genuine biological divergency rather than technical variation. We therefore evaluated BLAIP using a striatal interneuron snRNA-seq dataset^58^ comprising nine subtypes from humans, chimpanzees and bats. BLAIP achieved the highest AvgBIO of 0.76, and tied with Harmony for the highest AvgBatch of 0.71, outperforming the other evaluated foundation models in overall integration performance. Importantly, the species composition of the integrated subtypes remained broadly consistent with that of the original dataset, with bat cells remaining predominant in the species-associated *LMO3_BAT* and *FOXP2_TSHZ2_BAT* interneuron subtypes (Fig. 5g-h).

To further determine whether the integrated representations preserved fine-grained subtype identities, we evaluated cross-species subtype classification across varying training sample sizes. BLAIP consistently achieved the highest accuracy across all evaluated sample sizes. This advantage was particularly pronounced for *LMO3_BAT* and *FOXP2_TSHZ2_BAT*, for which BLAIP achieved accuracies close to 1.0 with low variation across repeated experiments, whereas the comparator methods achieved mean accuracy below 0.8 across the two subtypes (Fig. 5i-k). Thus, the alignment of shared cellular identities across species did not come at the expense of species-associated subtype distinctions.

Together, these results show that BLAIP provides a transferable representation space that supports integration across modalities, technologies and species, while retaining cell-type identity, spatial organization and species-associated subtype heterogeneity.

### 6. BLAIP enables virtual perturbation response prediction and cell-state transition modelling

Having demonstrated that BLAIP captures cellular identities and biological heterogeneity across diverse datasets, we next investigated whether its learned representations could support the prediction of cellular responses to genetic perturbations. Specifically, we evaluated BLAIP using two complementary Perturb-seq datasets. The mouse cortex Perturb-seq dataset reported by Zheng et al.^59^ enabled us to assess generalization from single-gene perturbations to unseen combinations, whereas the human fetal cortex CRISPRi Perturb-seq dataset reported by Ding et al.^60^ enabled us to examine responses to unseen single-gene knockdowns and their effects on cellular composition and cell-state transitions during cortical development (Methods).

For the mouse cortex benchmark, control-cell expression features and single-gene perturbation instructions were encoded as structured cell text, and BLAIP was jointly fine-tuned with an MLP expression decoder on four single-gene perturbations (*Foxg1*, *Nr2f1*, *Tbr1* and *Tcf4*). BLAIP and the decoder were subsequently frozen and used to predict transcriptional responses to 11 held-out combinations, comprising six two-gene, four three-gene and one four-gene combination (Fig. 6a-b).

**Fig. 6.**
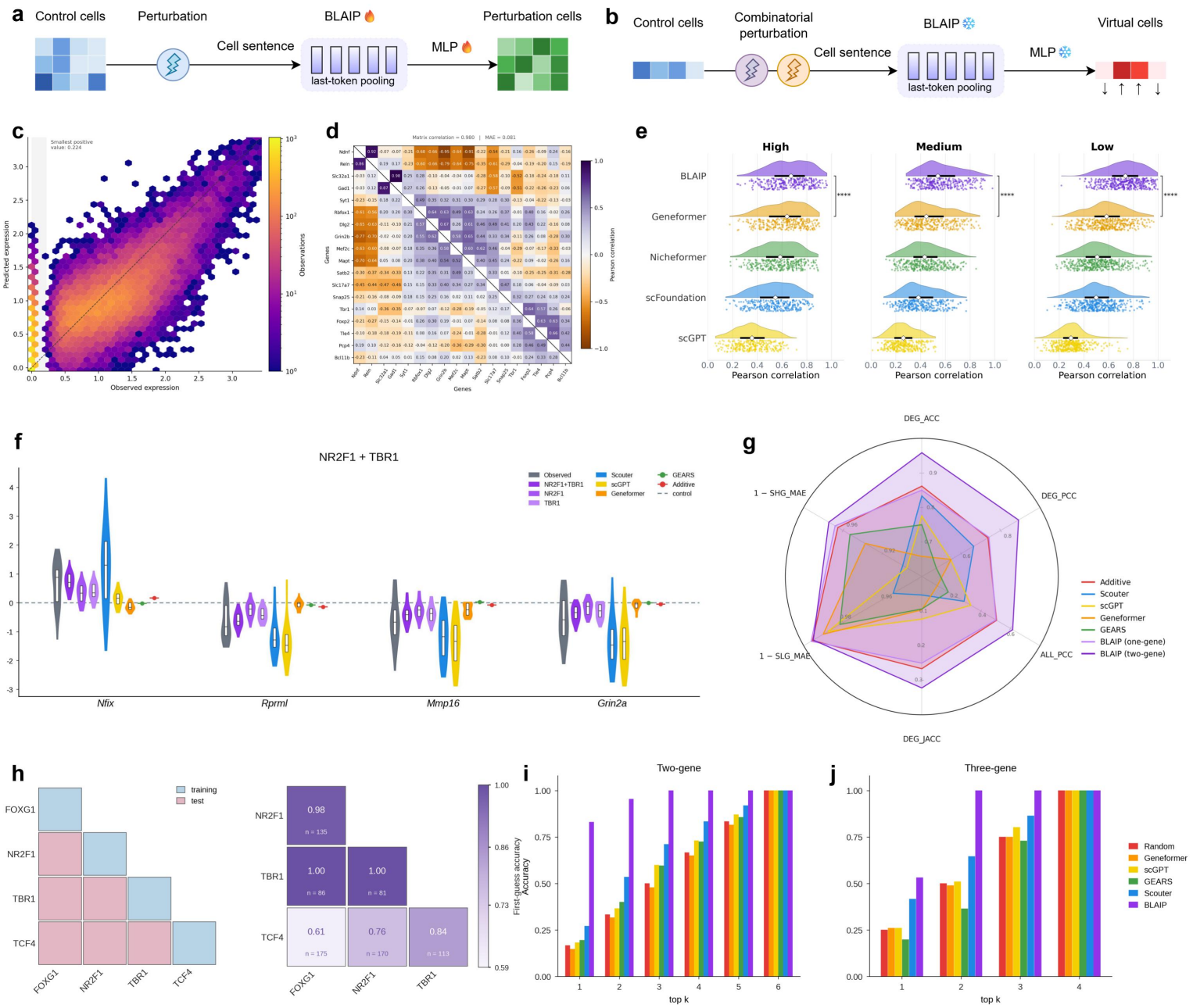
Prediction of combinatorial perturbation responses and identification of perturbation targets. a, Single-gene perturbation training. Control-cell features and perturbation instructions are encoded as a cell sentence, and BLAIP and an MLP expression decoder are jointly fine-tuned to predict post-perturbation expression. b, Prediction of responses to 11 held-out perturbation combinations with BLAIP and the decoder frozen after training on the *Foxg1*, *Nr2f1*, *Tbr1* and *Tcf4* single-gene conditions; the held-out set comprises six two-gene, four three-gene and one four-gene combination. c, Predicted versus observed expression in the mouse cortex Perturb-seq dataset. d, Observed and predicted pairwise gene-expression correlations in a triangular matrix display. Colours and values denote Pearson correlations; correlation between the matrices and mean absolute error (MAE) are reported above the heatmap. e, Pearson correlations between predicted and observed expression for high-, intermediate- and low-expression genes, comparing BLAIP with Geneformer, Nicheformer, scFoundation and scGPT. Brackets indicate Wilcoxon comparisons of BLAIP with Geneformer within each expression group. f, Observed and predicted responses of *Nfix*, *Rprml*, *Mmp16* and *Grin2a* to combined *Nr2f1+Tbr1* perturbation. Distributions include predictions from BLAIP and comparators, individual perturbations, the additive baseline and the control reference, as indicated. g, Perturbation-response evaluation using DEG_ACC, DEG_PCC, ALL_PCC, DEG_JACC, 1 − SLG_MAE and 1 − SHG_MAE. BLAIP results are shown separately for single-gene and two-gene perturbations, as indicated. DEG, differentially expressed gene; PCC, Pearson correlation coefficient. h, Reverse perturbation identification involving *Foxg1*, *Nr2f1*, *Tbr1* and *Tcf4*. The left matrix distinguishes single-gene training conditions from held-out two-gene combinations. The right matrix gives top-1 identification accuracy, with the number of evaluated samples, n, indicated for each combination. i,j, Top-k retrieval accuracy for two-gene (i) and three-gene (j) perturbation combinations. Retrieval is correct when the true combination is among the top k candidates. BLAIP is compared with the indicated methods and a random baseline.

Before evaluating responses to the held-out combinations, we first assessed whether BLAIP embeddings retained sufficient quantitative information to reconstruct gene expression. Reconstructed expression profiles showed strong agreement with experimental measurements (Fig. 6c) and closely recapitulated the observed gene-gene correlation patterns (matrix correlation = 0.980; mean absolute error (MAE) = 0.081; Fig. 6d). BLAIP achieved higher gene-wise Pearson correlations than the other evaluated foundation models, significantly outperforming Geneformer across high-, intermediate- and low-expression groups (Fig. 6e). These analyses show that the adapted BLAIP representations, coupled with an expression decoder, recovered quantitative transcriptional information relevant to perturbation-response prediction.

We next compared predicted and measured transcriptional responses to the held-out perturbation combinations in the mouse cortex dataset^59^. For the held-out *Nr2f1*+*Tbr1* perturbation condition, the predicted expression distributions of *Nfix*, *Rprml*, *Mmp16* and *Grin2a* closely matched those measured in cells carrying both perturbations (Fig. 6f). Across metrics assessing differential expression recovery, expression correlation and prediction error, BLAIP showed better overall performance than the comparator methods, including Scouter and GEARS (Fig. 6g). Notably, BLAIP was the only approach to outperform additive single-gene baseline, suggesting that it captures aspects of combinatorial perturbation responses beyond the superposition of individual perturbation effects.

To further assess whether BLAIP representations encode perturbation-specific molecular signatures, we performed reverse perturbation identification, in which the underlying genetic perturbations were inferred from cellular responses (Fig. 6h-j). For two-gene perturbations, BLAIP achieved an aggregate top-1 retrieval accuracy exceeding 0.80 and a top-2 accuracy above 0.90, whereas most comparator methods performed close to random guess (Fig. 6i). These results demonstrate that BLAIP can both predict transcriptional responses to unseen perturbation combinations and distinguish the molecular signatures associated with different genetic perturbations.

Having established its ability to predict transcriptional responses, we next evaluated whether BLAIP could capture the broader consequences of genetic perturbations for cellular differentiation. In the human fetal cortex CRISPRi Perturb-seq dataset^60^, BLAIP and the expression decoder were trained on 36 single-gene perturbations and evaluated on eight held-out targets (Methods). We focused on the individual knockdowns of *ARX*, *NR2E1* and *ZNF219*, three transcriptional regulators implicated in cortical neurogenesis and fate specification, whose perturbations were held out from training.

Relative to non-targeting controls, *ARX* knockdown in radial glia reduced expression of the inhibitory-neuron markers *GAD1* and *SP8* and increased expression of the excitatory-neuron markers *SATB2*, *NEUROD2*, *NEUROD6* and *SLA* (Fig. 7a). Across the three knockdown conditions, BLAIP closely recapitulated the numbers and lineage distribution of upregulated and downregulated genes in excitatory neurons, inhibitory neurons and radial glia, including both lineage-associated and shared transcriptional responses (Fig. 7b). A candidate perturbation-response association network derived from predicted expression changes across all eight held-out targets further highlighted associations between the perturbed transcription factors and responsive genes, including lineage markers and genes exhibited shared responses to multiple perturbations (Fig. 7c). BLAIP also achieved the highest overall performance across metrics assessing differential-expression recovery, expression correlation and prediction error (Fig. 7f).

**Fig. 7.**
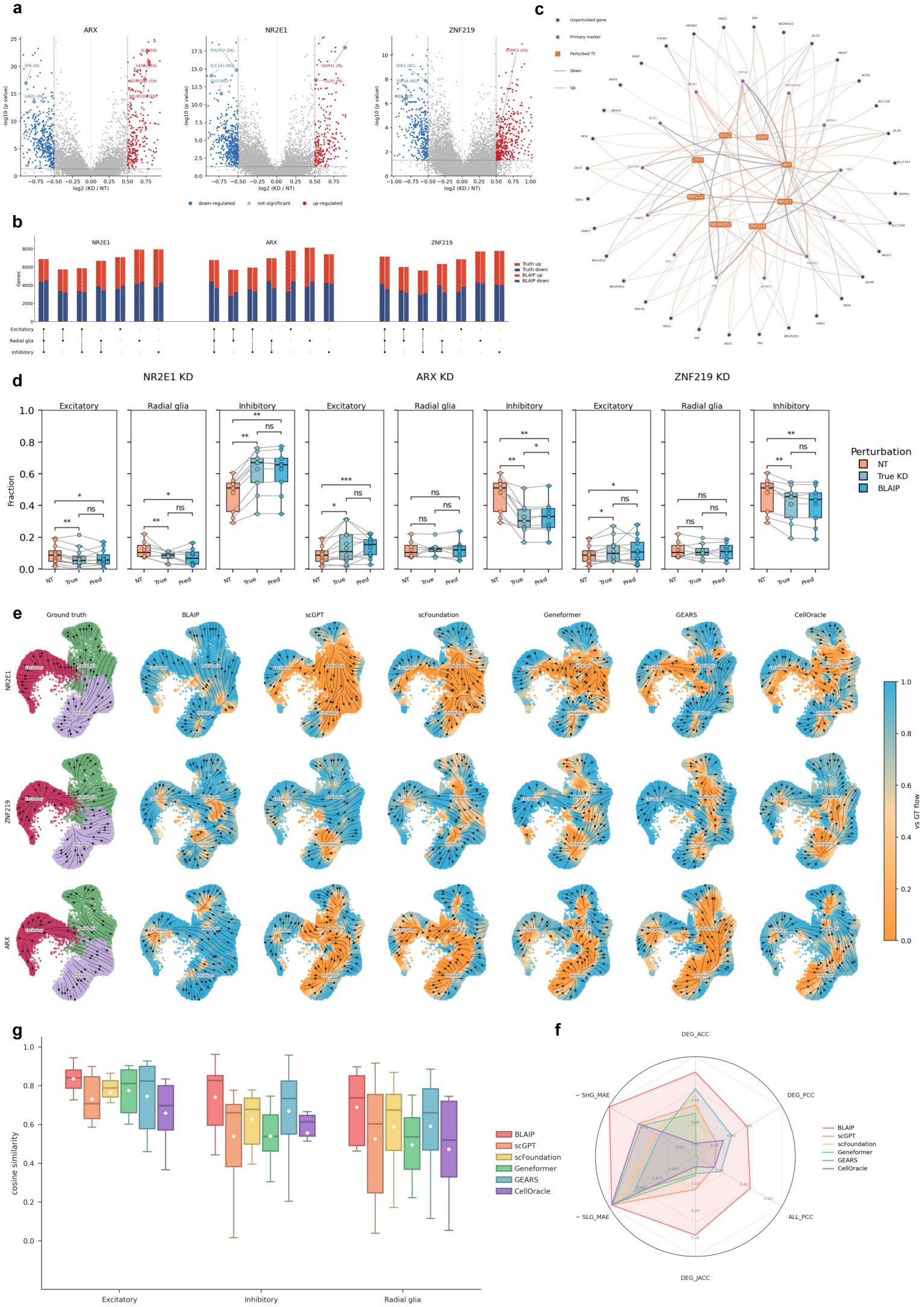
Prediction of lineage-associated transcriptional responses and cell-state changes. a, Differential expression after CRISPRi knockdown of *ARX*, *NR2E1* or *ZNF219* relative to non-targeting controls in radial glia from the human fetal cortex CRISPRi Perturb-seq dataset. Volcano plots show log₂ fold change and −log₁₀(P value), with Wilcoxon tests used for comparisons. Red and blue denote upregulated and downregulated genes; grey denotes genes without significant changes. Selected lineage markers are labelled. b, Observed and predicted numbers of upregulated and downregulated genes in excitatory neurons, radial glia, inhibitory neurons and their intersections. Connected-dot matrices identify lineage combinations; red and blue denote upregulation and downregulation, with solid and hatched bars distinguishing observed and predicted responses. c, Candidate perturbation-response association network derived from predicted expression changes. Orange squares denote perturbed transcription factors, purple nodes denote selected markers and black nodes denote other genes. Orange and grey edges indicate predicted increases and decreases in expression, respectively. d, Observed and predicted lineage proportions after *NR2E1*, *ARX* or *ZNF219* knockdown. Colours distinguish non-targeting controls (NT), observed knockdown (true KD) and BLAIP predictions. Lines connect corresponding observations. Comparisons use Wilcoxon tests; ns denotes no significant difference. e, Cell-state displacement fields mapped onto a UMAP developmental space by optimal transport. Rows correspond to *NR2E1*, *ZNF219* and *ARX* perturbations; columns compare the reference with BLAIP and comparator predictions. Reference maps show cell classes. Prediction maps show agreement with the reference flow, from lower (orange) to higher (blue) agreement; arrows indicate displacement directions. f, Aggregate prediction performance measured by DEG_ACC, DEG_PCC, ALL_PCC, DEG_JACC, 1 − SLG_MAE and 1 − SHG_MAE. g, Cosine similarity between the mean predicted state-displacement vectors and reference differentiation directions in excitatory neurons, inhibitory neurons and radial glia. Colours denote methods. DEG, differentially expressed gene; PCC, Pearson correlation coefficient; MAE, mean absolute error.

Beyond transcriptional changes, we examined whether BLAIP could predict the perturbation-induced alternations in cellular compositions. The predicted proportions of excitatory neurons, inhibitory neurons and radial glia were largely consistent with experimental observations across *ARX*, *NR2E1* and *ZNF219* knockdowns. BLAIP also recapitulated the direction of several experimentally significant shifts in lineage composition, including an increase in the proportion of inhibitory neurons following *NR2E1* knockdown and a decrease following *ARX* knockdown (Fig. 7d). These findings indicate that BLAIP captures perturbation responses not only at the molecular level but also at the level of cellular population level.

Finally, to investigate how genetic perturbations reshape cellular state landscapes, we applied optimal transport to cellular embeddings to estimate perturbation-associated cell-state displacements. The displacement fields derived from BLAIP predictions closely resembled those inferred from the measured expression profiles of control and knockdown cells (Fig. 7e). Compared with CellOracle, GEARS and other foundation models, BLAIP achieved the highest aggregate cosine similarity to the reference differentiation directions within each of the three major lineages (Fig. 7g). Further evaluation across seven cellular subtypes provided a finer-grained assessment of perturbation-associated cell-state changes (Fig. S5).

Together, these results demonstrate that BLAIP generalizes transcriptional responses to unseen genetic perturbations and captures their consequences across multiple levels of cellular organization, from gene-expression changes to lineage composition and cell-state transitions. These capabilities extend BLAIP from characterizing observed cellular states to predicting how genetic perturbations reshape gene expression, lineage composition and cell states during brain development.

## Discussion

The rapid expansion of single-cell and spatial transcriptomic atlases has created unprecedented opportunities to study cellular diversity, yet translating this accumulated information into transferable biological knowledge remains challenging. Although foundation models have expanded the range of tasks accessible to single-cell transcriptomics, generalizing across generalizing across heterogeneous biological datasets and supporting diverse analytical tasks within a unified framework remain important challenging^61^. Here, we addressed these challenges by assembling MAPbrain-126M, a large-scale brain transcriptomic resource spanning primate species, brain regions and life stages, and developed MAPbrain-corpus, which organizes transcriptomic features and biological context into structured, instruction-formatted training examples. Building on these complementary resources, we developed BLAIP, a domain-adapted language model framework for brain single-cell and spatial transcriptomics. Whereas single-cell foundation models primarily use specialized omics encoders, BLAIP adapts an existing pretrained language model through structured transcriptomic representations and multistage post-training. This approach enables instruction-guided biological predictions and the extraction of transferable cell embeddings within a shared model framework.

A distinguishing feature of BLAIP is its ability to combine instruction-guided biological prediction with transferable cellular representations within a shared model framework. By incorporating highly expressed genes, cluster-level differentially expressed genes and spatial-neighbourhood information into structured text, BLAIP connects molecular features with biological context, enabling the interpretation of cellular identities at both transcriptional and anatomical levels across species, brain regions and sequencing technologies. Beyond discrete label prediction, the ability of BLAIP embeddings to retain cell-type distinctions and spatial organization without task-specific adaptation suggests that domain post-training captures biologically meaningful relationships beyond those explicitly required by individual annotation tasks. With additional task-specific adaptation, these representations supported integration across modalities, platforms and species while preserving cell-type identity, spatial organization and species-associated subtype distinctions. This balance between technical alignment and biological preservation is particularly important in comparative transcriptomics, where dataset-associated variation may reflect genuine biological divergence rather than technical differences. Furthermore, BLAIP extended the utility of these representations to predictive modelling of cellular responses to genetic perturbations. Its ability to generalize from individual perturbations to previously unseen combinations and outperform an additive single-gene baseline suggests that the adapted representations capture aspects of combinatorial perturbation effects beyond independent perturbation responses. The prediction of transcriptional changes, lineage composition and perturbation-associated cell-state displacements in the developing human cortex further illustrates their utility in modelling cellular responses across multiple levels of biological organization. Although these predictions do not establish causal regulatory mechanisms or directly reconstruct developmental trajectories, they provide a computational basis for generating experimentally testable hypotheses about cellular differentiation.

From a model-development perspective, BLAIP illustrates the potential of domain adaptation using pretrained general-purpose language models as an alternative to developing specialized omics models from scratch. Conventional single-cell foundation models commonly undergo large-scale self-supervised pretraining on extensive collections of cellular expression profiles. BLAIP builds on the Llama 3.1 8B Base model, pretrained on general text, and adapts it to brain transcriptomics using approximately 1.28 million structured domain examples through supervised fine-tuning, reinforcement learning and hybrid training. Rather than requiring de novo pretraining on cellular expression profiles, this strategy emphasizes the organization of domain-specific training data and supervision to adapt an existing language model to specialized biological tasks. These results demonstrate that carefully structured domain data and targeted post-training can equip an existing language model with specialized transcriptomic capabilities. Compared with ultra-large general-purpose language models, BLAIP’s 8B-parameter architecture also facilitates local deployment when data privacy is a priority.

Several limitations remain. First, domain post-training primarily focuses on single-cell and spatial transcriptomics and does not systematically incorporate other molecular modalities, such as chromatin accessibility, proteomics, metabolomics or other molecular modalities. Second, the structured text representation relies mainly on highly expressed genes and their combinations. Although this maps high-dimensional expression data into language-model inputs, it compresses continuous expression values and may lose information about regulators expressed at low levels, expression amplitudes and finer transcriptomic changes. Third, although shared model weights support multiple instruction-based prediction tasks, data integration and perturbation-response prediction still require additional feature adaptation or supervised training. Finally, explicit reasoning text does not necessarily provide a faithful account of the model’s internal decision process^62^. Model-generated biological explanations require independent validation.

These limitations suggest several directions for future work. Joint modelling of quantitative expression features and instruction-based biological context, together with additional molecular modalities, could provide a more comprehensive representation of cellular states and regulatory processes. Incorporating biologically grounded reasoning examples, literature retrieval and external analytical tools may further connect model predictions with established biological knowledge and experimentally testable hypotheses.

More broadly, BLAIP highlights the potential of combining large-scale biological resources, structured domain knowledge and language-model post-training to develop specialized models that support both biological interpretation and predictive analysis. As transcriptomic atlases continue to expand in scale and biological diversity, the challenge increasingly lies not only in generating cellular measurements but also in transforming these observations into knowledge that can be transferred across experimental and biological contexts. By connecting instruction-guided prediction with transferable cellular representations, BLAIP provides a framework for addressing this challenge in brain transcriptomics and offers a potential strategy for extending domain-adapted language models to other biological systems.

## Data availability

The datasets used in this study are available subject to the access conditions of their respective repositories. Sources underlying MAPbrain-126M are listed in Supplementary Table 1; Supplementary Table 2 lists the evaluation datasets, their reported sources and the corresponding figures.

## Code availability

Custom code for data processing, model training, inference and evaluation, together with the trained model weights, will be made publicly available upon publication.

## Author Contributions

X.W. conceived and supervised the project and designed the experiments. B.H. designed the method with contributions from J.Z. and M.W. B.H. curated and harmonized the datasets for model training. B.H. and J.Z. ran the benchmarks. B.H., J.Z. and W.W. performed data analysis and visualization. M.W. contributed to the interpretation of the results. B.H., J.Z., M.W. and X.W. wrote and revised the manuscript. All authors read and approved the final manuscript.

## Declarations

The authors have no conflicts of interest to declare.

## Acknowledgements

This work was supported by the Science and Technology Innovation 2030-Brain Science and Brain-inspired Intelligence Project of China (2026ZD0222500), the National Natural Science Foundation of China (NSFC) (32192411), the New Cornerstone Science Foundation, the Fundamental Research Funds for the Central Universities and Changping Laboratory.

## Methods

### Post-training data collection and curation

We extended the existing MAPbrain database with primate brain single-cell RNA-sequencing and spatial transcriptomic data from CELLxGENE^63^ and recently published studies. Samples from aged individuals were added to improve coverage across species, brain regions and life stages. The resulting MAPbrain-126M resource contains approximately 126 million cells from seven primate species, more than 150 brain regions and over 250 harmonized cell types, spanning prenatal, postnatal, adult and aged stages. Sources underlying MAPbrain-126M are listed in Supplementary Table 1. Samples used for model post-training were organized separately as MAPbrain-corpus and represent a subset of this resource.

### Metadata harmonization and preprocessing

To address differences in cell-type nomenclature, anatomical definitions and life-stage assignments among studies, we used large language models to assist with metadata harmonization and established a shared annotation hierarchy. Original study annotations were retained, and cell types were organized into four hierarchical levels. The broadest level comprises seven classes: Neuron, Glia, Immune cell, Progenitor & Stem cell, Vascular & Stromal cell, Epithelial cell and Non-neural cell. Brain-region annotations are organized into five levels, with Forebrain, Midbrain and Hindbrain at the broadest level. Life stages were harmonized as Prenatal, Postnatal, Adult and Aged, while retaining original age information where available. We normalized expression matrices before constructing cell and cluster sentences.

### Evaluation dataset selection

Evaluation data were divided into in-distribution and out-of-distribution sets. Evaluation datasets are listed in Supplementary Table 2. In-distribution test samples came from the same data sources as the training corpus but excluded cells used for post-training. Out-of-distribution data came from independent datasets or non-primate species. The human ALS multiome RNA dataset supported cluster annotation and few-shot adaptation; mouse ageing MERFISH data were used for cell-type annotation, and both mouse ageing MERFISH and mouse ageing snRNA-seq were used for integration. The four-primate cerebellum snRNA-seq dataset was used to evaluate cross-species cell-type annotation. Mouse cerebellum Slide-seqV2, human PD snRNA-seq and mouse MOp scRNA-seq were used for zero-shot representation analysis, with supervised linear probing reported separately. Integration experiments used mouse hemibrain MERFISH, mouse hemibrain STARmap PLUS, mouse hemibrain CosMx and striatal interneuron snRNA-seq, with a frozen BLAIP backbone and a trained MLP projection. Mouse cortex Perturb-seq was used to evaluate 11 held-out perturbation combinations after single-gene adaptation, and human fetal cortex CRISPRi Perturb-seq was used to evaluate eight held-out single-gene perturbations and associated cell-state changes.

### Evaluation settings

We distinguished the following evaluation settings. For zero-shot instruction-guided annotation, BLAIP predicted spatial domains or cell types without target-specific fine-tuning. For representation analysis, we extracted embeddings with the model weights fixed. Linear probing added a classification head fitted to frozen embeddings using labelled target cells. For LoRA adaptation, we fitted adapters using labelled cells from human ALS multiome RNA, mouse ageing MERFISH or the human subset of four-primate cerebellum snRNA-seq. BLAIP received 20 labelled cells per type for mouse ageing MERFISH and 1, 10, 30 or 50 labelled cells per type for the human ALS few-shot comparisons. Integration and perturbation prediction required additional training. For integration, we fitted an MLP projection to frozen embeddings using contrastive alignment. For perturbation prediction, BLAIP and an expression decoder were jointly fine-tuned. We used optimal transport to estimate the resulting cell-state displacements.

### Definition of post-training tasks

We designed ten post-training tasks at the cell, cluster and gene levels to connect transcriptomic features at different biological scales with task semantics. Cell-level tasks comprise cell_type_annotation, cell_stage_inference and cell_spatial_niche, which infer cell identity, life stage or spatial attributes from expression features and available local context. Cluster-level tasks comprise cluster_annotation, cluster_stage_inference, cluster_region_inference and subcluster_celltype_annotation, which predict cluster identities and related attributes using differentially expressed genes and contextual metadata. Gene-level tasks comprise cell_generate, cell_sentence_recovery and cluster_DEG_generate, which support learning of relationships among gene combinations, cell states and cluster features.

### MAPbrain-corpus construction

Training examples were constructed by stratified sampling of the harmonized data using dataset, batch, cell-type and brain-region information. For single-cell tasks, the top K genes ranked by normalized expression were selected for each cell (K = 100 by default), and their names were combined with metadata to form a structured cell sentence. Where spatial measurements were available, we could include highly expressed genes from neighbouring cells as context. For cluster-level tasks, clusters were defined by dataset, batch and cell type. A cluster sentence was constructed from its top K differentially expressed genes (K = 20 by default) and associated context. Separate instruction templates were designed for each task and expanded to 20 phrasings with a language model to reduce dependence on a single prompt format. The resulting MAPbrain-corpus contains approximately 1.28 million structured training examples.

### Cold-start reasoning data generation

We sampled 20,000 candidate prompts from MAPbrain-corpus. DeepSeek-V4 Flash^64^ served as a teacher model and generated eight candidate responses per prompt, with explicit reasoning within

<reason> and </reason> tags and a final predicted answer. We checked the generated answers against the original reference labels. To select prompts of intermediate difficulty, we excluded prompts for which all eight answers were correct or all eight were incorrect. For the remaining prompts, we retained only responses with the correct final answer. This yielded approximately 33,800 cold-start examples, about 21% of all candidate responses. Repeated sampling allowed more than one retained response per original prompt.

### Model architecture

BLAIP uses the Llama 3.1 8B Base model as its backbone, with a decoder-only Transformer architecture. Input tokens are embedded in a 4,096-dimensional hidden space and processed through 32 Transformer decoder layers. Each layer contains RMSNorm, an attention sublayer and a feedforward network. The language-model head projects output hidden states into the vocabulary space for autoregressive next-token prediction.

### Three-stage post-training strategy

BLAIP undergoes three stages of post-training. The first stage, cold-start supervised fine-tuning (SFT), uses structured transcriptomic tasks and filtered responses to train the model to generate reasoning text and an answer in the required format. The second stage starts from the SFT model and applies GSPO for sequence-level reinforcement learning, using format and answer-correctness rewards to refine model outputs. The third stage, hybrid SFT, introduces both direct-answer and explicit-reasoning conversation templates so that the same model parameters support fast mode and thinking mode. These modes differ in their output instructions and formats; generating explicit reasoning text is not assumed to confer higher predictive accuracy.

### Supervised fine-tuning objective

SFT uses an autoregressive negative log-likelihood loss. Let *x* denote the input task prompt, *y* = (*y*_1_, …, *y_T_*) the target response sequence, and *π_θ_* the language model with parameters *θ*. The objective is

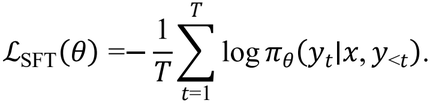

where *T* is the number of target-response tokens included in the loss. This objective maximizes the conditional probability of the reference response given the transcriptomic features and task instruction.

### GSPO reinforcement learning objective

The second stage uses GSPO^37^, which computes importance ratios from the length-normalized likelihood of each complete generated sequence and applies policy clipping at the sequence level. Let *x*∼ *D* denote an input prompt and *y*_1_, …, *y_G_* the responses generated for that prompt by the old policy π*_θold_*, with *G* responses per group. The objective to be maximized is

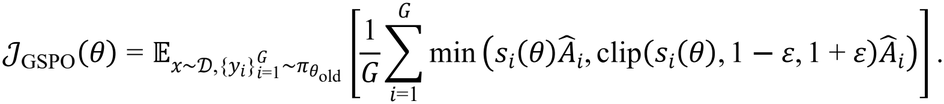

The sequence-level importance ratio is defined as

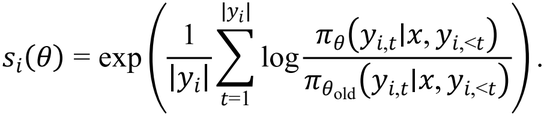

The group-normalized advantage for each response is

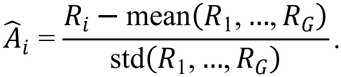

where *R_i_* is the reward for response *i* and *ε* specifies the clipping range. Training can minimize ℒ_GSPO_ =− J_GSPO_. Whereas SFT supplies the correct answer directly, this approach samples and scores multiple responses, encouraging those with rewards above the group mean and discouraging those below it.

### Reward function

The reinforcement-learning reward combines format compliance and answer correctness with weights of 0.1 and 0.9, respectively. The format reward checks whether a response presents the reasoning text and final answer in the specified format, for example,

<reason>…</reason> followed by the final response field. The correctness reward is 1 when the final prediction matches the reference label and 0 otherwise. The weighted sum of these two components scores each generated response.

### Training configuration

SFT and hybrid training use the LLaMA-Factory framework^65^, and reinforcement learning uses the VERL framework^66^. Initial SFT runs for three epochs with a learning rate of 8 × 10^−5^ and a batch size of two per GPU. GSPO runs for fifteen epochs with a learning rate of 8 × 10^−5^ and the same per-GPU batch size. Hybrid SFT uses the same configuration as the first stage. The complete training procedure takes approximately two weeks on eight NVIDIA A100 GPUs.

### Task-specific LoRA adaptation

For experiments requiring supervised adaptation to a target task, we use LoRA^67^ through LLaMA-Factory, introducing trainable low-rank updates into selected linear transformations instead of updating all backbone parameters. Unless otherwise specified, the LoRA rank is 64 and alpha is 128. Adaptation runs for three epochs with a learning rate of 8 × 10^−5^ and a batch size of two per GPU.

### Cell embedding extraction and linear probing

To assess the biological information encoded in the model’s internal representations, we extracted cell embeddings with BLAIP’s parameters held fixed. Specifically, we applied last-token pooling to the final hidden layer, mapping each structured cell prompt to a fixed 4,096-dimensional, task-conditioned cell representation. For spatial-feature analysis, we further derived a compact 512-dimensional representation by selecting a subset from the original 4,096-dimensional embedding using spatial structure metrics. For zero-shot representation analyses, these frozen embeddings were evaluated directly without additional supervision. To further assess the linear separability of biological features within these frozen representations, we performed linear probing by training a supervised linear classification head on embeddings extracted from labelled training cells and evaluated performance on held-out test cells.

### Projection network for multi-dataset integration

Frozen BLAIP embeddings were projected to a shared latent space using a lightweight MLP for integration across batches and data sources. The projector comprised two linear layers separated by a GELU activation, with input, hidden and output dimensions of 4,096, 256 and 64, respectively. During training, an auxiliary MLP decoder reconstructed the original embeddings from the projected representations for reconstruction regularization. The decoder used the same layer structure and hidden dimension as the projector, with the input and output dimensions interchanged. Pair construction and network training used the cell embeddings and batch identifiers. The trained projector was applied to all cells to obtain integrated representations for downstream analysis.

### Contrastive alignment and reconstruction regularization

For integration datasets, positive pairs were identified using mutual nearest neighbours (MNNs)^68^ matches between batches in the original BLAIP embedding space, based on cosine similarity. For each eligible anchor, the highest-similarity match with a cosine similarity of at least 0.7 was retained. Negative pairs were randomly sampled from the same batch as the anchor, excluding the anchor itself. The projector and decoder were jointly optimized using a cosine-distance triplet loss ℒ*_t_*_riplet_ with a margin of 0.2 and an embedding reconstruction loss. The reconstruction loss ℒ*_r_*_ec_ measured the cosine distance between reconstructed and original embeddings, averaged over anchor, positive and negative cells. The total objective was:

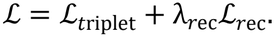

where hyperparameter λ*_r_*_ec_ controls the contribution of the reconstruction loss and was set to 0.1 by default. The networks were trained for 100 epochs with a learning rate of 10^−3^ and mini-batches of 1,024 triplets.

### Perturbation-response expression prediction

Perturbation-response prediction uses cell representations extracted by BLAIP. During adaptation to perturbation data, perturbation conditions are encoded in the structured cell input, and an expression decoder comprising LayerNorm, two linear layers and GELU activation is trained to predict post-perturbation gene expression. The decoder has an input dimension of 4,096, a hidden dimension of 512 and an output dimension equal to the number of predicted genes. Decoder training uses a learning rate of 8 × 10^−4^, a batch size of 256 and a maximum of 80 epochs. In the mouse cortex Perturb-seq experiment, BLAIP and the decoder are jointly fine-tuned on four single-gene perturbations (*Foxg1*, *Nr2f1*, *Tbr1* and *Tcf4*) and then frozen to predict responses to 11 held-out combinations: six two-gene, four three-gene and one four-gene combination. In the human fetal cortex CRISPRi Perturb-seq benchmark, BLAIP and the decoder are trained on 26,369 cells spanning 36 non-control single-gene perturbations, and then evaluated on 5,070 cells from eight held-out perturbation genes: *ARX* (915 cells), *CTCF* (669), *NEUROD2* (473), *NR2E1* (718), *PHF21A* (197), *SOX2* (982), *SOX9* (617) and *ZNF219* (499). *ARX*, *NR2E1* and *ZNF219* are highlighted as the three illustrative held-out perturbations.

### Reverse perturbation identification

To identify perturbations, we use the difference between the embeddings of paired perturbed and control cells as a classification feature. For single-gene perturbations, logistic regression is applied to standardized features, with fivefold cross-validation to assess how accurately the perturbed gene is identified. For two- or three-gene combinations, probabilities from the corresponding single-gene classifiers are summed. Candidate combinations are ranked by their cumulative scores to calculate top-k retrieval accuracy.

### Cell-state displacement and optimal transport

We use optimal transport (OT)^69^ to compute a transport plan between the empirical distributions of control and perturbed cells. Uniform mass is assigned within both the source and target distributions. Cell-state displacement analyses compare the observed control and perturbation-associated cell-state distributions and display displacement fields in a shared low-dimensional visualization.

### Evaluation metrics

Spatial-domain identification is evaluated using ARI, NMI, accuracy and macro-F1. For unsupervised methods, a contingency table is constructed between clusters and reference domain labels, and the Hungarian algorithm identifies the one-to-one cluster–label assignment that maximizes the number of matched samples. Accuracy and macro-F1 are calculated after matching; extra clusters without a match remain unassigned. ARI and NMI are calculated from the original cluster partitions and do not depend on label matching.

Cell-type annotation is evaluated using accuracy, precision, recall and macro-F1. Cross-species retention is first calculated as the ratio of macro-F1 in each target species to that in the human reference. Ratios for chimpanzees, macaques and marmosets are then averaged with weights proportional to their evolutionary divergence times from humans. Cell-embedding quality is evaluated using AvgBIO, AvgBatch^10^ and the corresponding cell-type prediction metrics. AvgBIO is the mean of ARI, NMI and cell-type silhouette, and AvgBatch is the mean of batch silhouette and graph connectivity. The overall score is calculated as 0.6×AvgBIO+0.4×AvgBatch. Integration across spatial transcriptomic platforms is evaluated using PCR, iLISI and kBET for batch correction, and PAS, spatial coherence and CHAOS^70^ for preservation of spatial biological structure.

In silico perturbation and cell-state predictions are evaluated using the expression-response metrics DEG_ACC, DEG_PCC, ALL_PCC, DEG_JACC, 1 − SLG_MAE and 1 − SHG_MAE, together with cosine similarity for cell-state displacement alignment. We evaluate expression-response predictions by comparing predicted and observed changes in mean expression relative to controls. The 30 genes with the largest absolute observed changes define the reference set. DEG_ACC is the fraction of reference genes with matching predicted and observed change directions, and DEG_PCC is the Pearson correlation between predicted and observed changes across this set. DEG_JACC is the Jaccard similarity between the observed and predicted top-30 gene sets, ranked separately by absolute change. ALL_PCC is the Pearson correlation across all evaluated genes, with negative correlations set to zero before averaging. For the remaining genes, SLG_MAE and SHG_MAE measure mean absolute errors in predicted expression changes for genes with mean control expression below the median or at or above it, respectively. Both are reported as 1 − MAE, clipped to [0, 1]. Cell-state displacement alignment is quantified by the cosine similarity between a population’s mean predicted displacement vector and the vector from its centroid to the centroid of the target differentiated population.

### Ablation analyses and inference-mode comparisons

We compared models after cold-start SFT, GSPO and hybrid SFT to assess the effects of successive post-training stages on spatial-domain annotation, cell-type annotation and cell representation quality (Figs. S4 and S6). Spatial-domain annotation was evaluated on 32 marmoset cerebellar sections. To assess the contribution of spatial context, we compared spatial-domain and cell-type annotation performance with and without spatial-neighbourhood information (Figs. S1d and S2a). We also compared mean-token and last-token pooling for embedding extraction (Fig. S3a) and fast and thinking modes for cluster-level cell-type annotation (Fig. S7).

### Statistical analysis

Where means are shown, error bars indicate standard deviations (s.d.), unless otherwise specified. For Fig. 2e, we used one-sided Mann-Whitney U tests to assess whether each marker was more highly expressed in its predicted target domain than at the remaining spatial locations in marmoset cerebellar section T502. P values were adjusted using the Benjamini-Hochberg (BH) correction across the marker tests for this section. For Fig. 2m, BLAIP and comparator F1 scores were paired by section within each anatomical domain and dataset. We used one-sided Wilcoxon signed-rank tests to assess whether BLAIP achieved higher F1 scores and applied BH correction jointly across all domain-by-method comparisons in both datasets. For Fig. 6e, Pearson correlation coefficients obtained using BLAIP and each comparator were paired by gene within the low-, intermediate- and high-expression groups (n = 400, 309 and 291 genes, respectively). Comparisons used two-sided Wilcoxon signed-rank tests, with BH correction applied jointly across all 12 comparisons (three expression groups × four comparator methods). Only comparisons between BLAIP and Geneformer are displayed. For Figs. S1d, S2a, S6b, 3g and S7a, we used two-sided Wilcoxon signed-rank tests. Scores were paired by section in Fig. S1d (n = 32 sections), by dataset in Fig. S2a (n = 3 datasets) and Fig. S6b (n = 6 datasets), and by batch in Fig. 3g and Fig. S7a (n = 79 batches). In Figs. 2e, 2m, 3g, 6e, 7d, S1d, S2a and S6b, statistical significance was assessed using BH-adjusted P values (*P < 0.05, **P < 0.01, ***P < 0.001 and ****P< 0.0001, respectively).

### Benchmark methods

Comparators fall into three categories: task-specific methods, single-cell foundation models and general-purpose large language models. Foundation models include scGPT, scFoundation, Geneformer, Nicheformer, UCE, LangCell and Cell2Sentence (C2S). General-purpose language models include GPT-5.6 Luna, Claude Sonnet-5, Gemini-3.1 Flash, DeepSeek-V4, GLM-5.2, Kimi-K2.6, Llama 3.1 8B Instruct and Qwen3-8B. Dedicated spatial-domain baselines include Scanpy^71^, SpaGCN^72^, BayesSpace^73^, SEDR^74^, GraphST^75^, STAGATE^76^ and SEPAR^77^. Dedicated cell-type annotation baselines include PCA with logistic regression, Seurat^78^, SingleR^79^ and scVI^80^. Embedding and integration analyses include PCA and Harmony^81^, and perturbation analyses include GEARS^82^, CellOracle^83^ and Scouter^84^.

---

**Supplementary Fig. 1.**
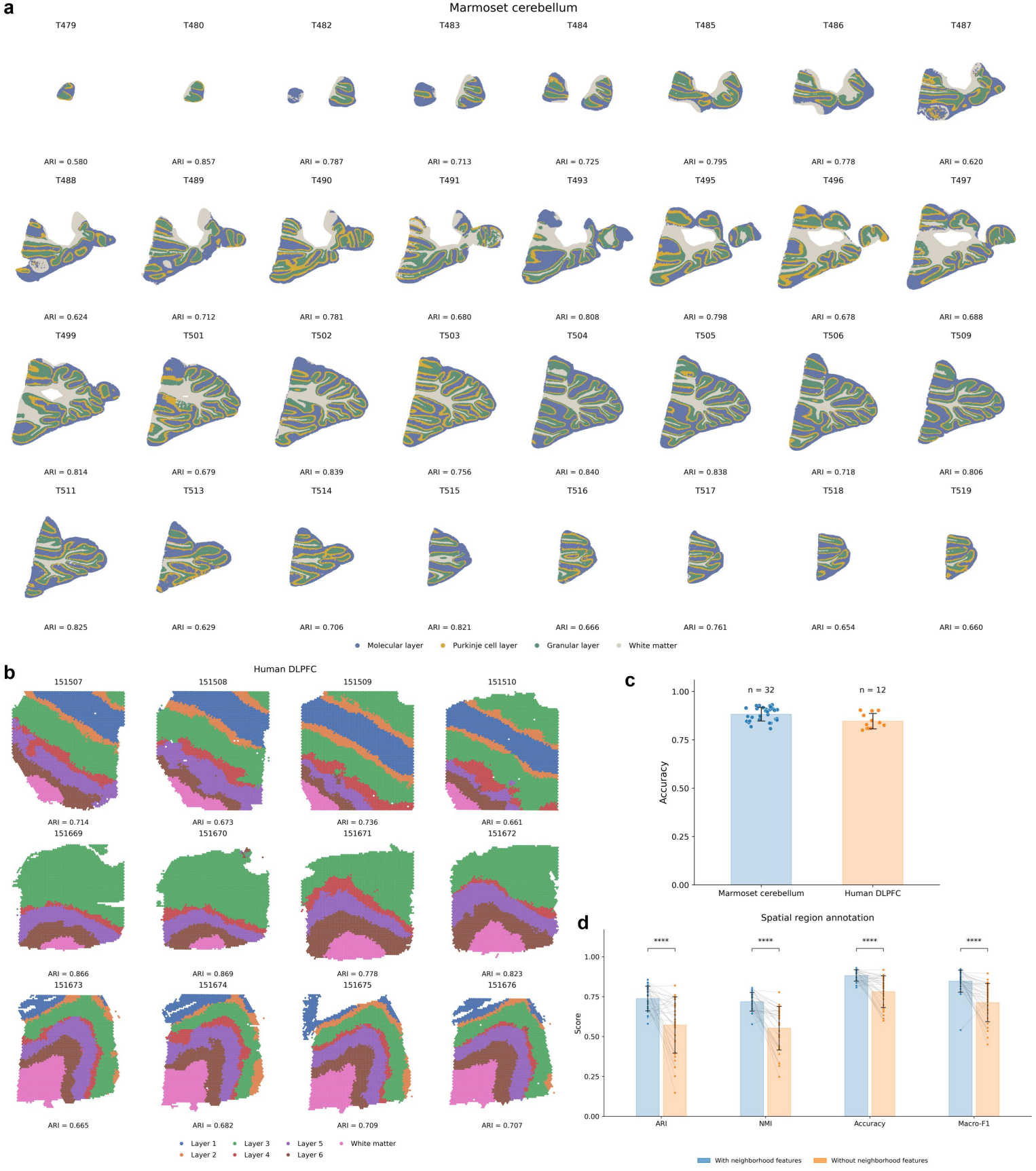
Spatial-domain annotation across sections and the contribution of spatial context. a, BLAIP predictions for 32 sections from the marmoset cerebellum Stereo-seq dataset. Section identifiers and adjusted Rand indices (ARIs) are shown above each map; colours denote molecular layer, Purkinje cell layer, granular layer and white matter. b, BLAIP predictions for 12 sections from the human DLPFC Visium dataset. Section identifiers and ARIs are shown above each map; colours denote cortical layers 1-6 and white matter. c, Annotation accuracy across marmoset cerebellar sections (n = 32) and human DLPFC sections (n = 12). Each point represents a section; bars and error bars indicate means±s.d. d, ARI, NMI, accuracy and macro-F1 with and without spatial-neighbourhood expression features in the marmoset cerebellum Stereo-seq dataset. Each point represents one section, and lines connect scores from the same section (n = 32); Bars and error bars indicate means±s.d. Comparisons used two-sided Wilcoxon signed-rank tests paired by section.

**Supplementary Fig. 2.**
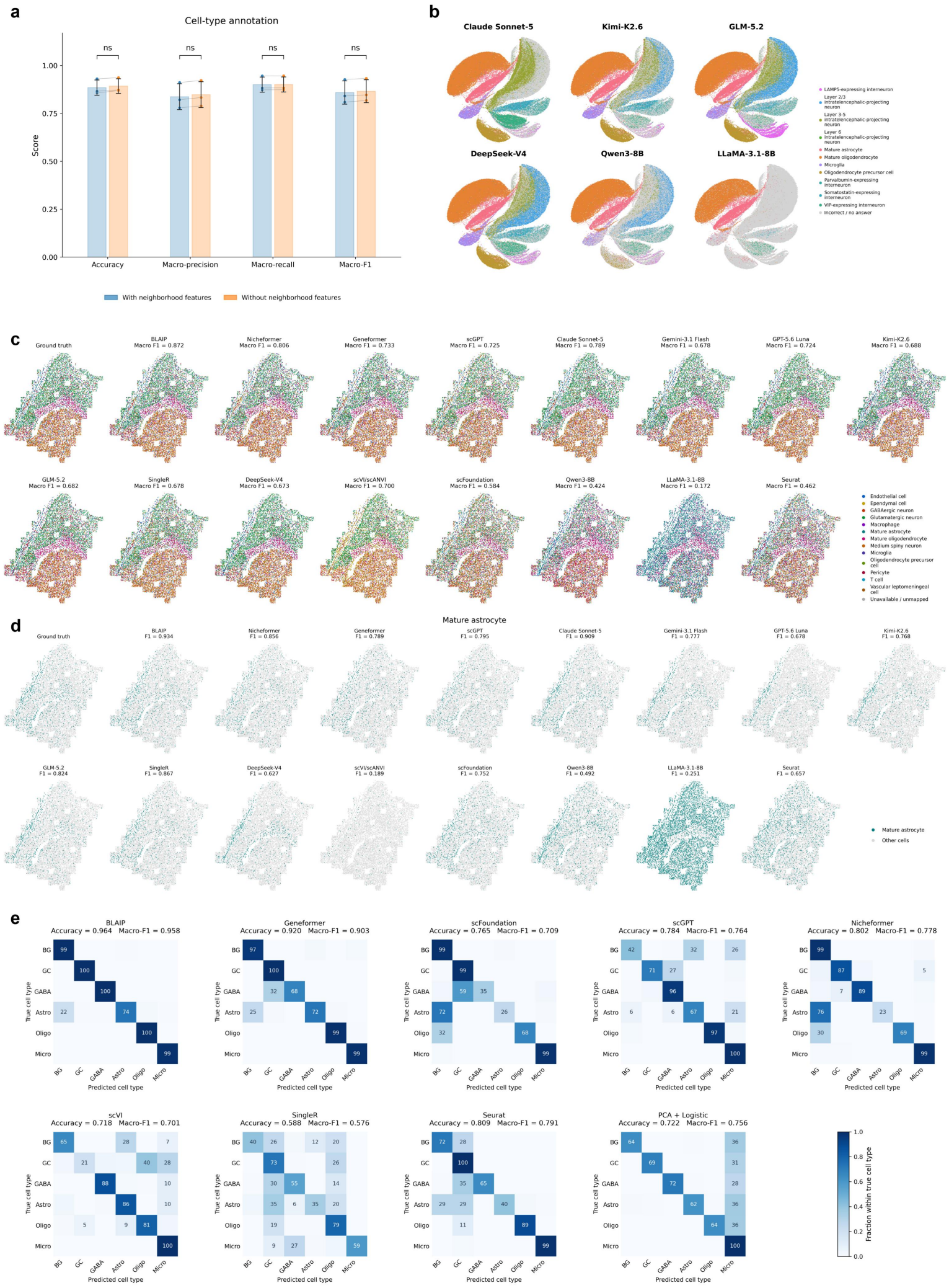
Additional cell-type annotation comparisons. a, Accuracy, macro-precision, macro-recall and macro-F1 with and without spatial-neighbourhood expression features across three spatial transcriptomic data. Each point represents one dataset, and lines connect scores for the same dataset. Bars and error bars indicate means±s.d. across datasets. Comparisons used two-sided Wilcoxon signed-rank tests paired by dataset, and ns denotes no significant difference. b, UMAPs of zero-shot cluster annotations by the indicated general-purpose language models in the human ALS multiome RNA dataset. Colours denote predicted cell identities. c, Spatial maps of reference and predicted cell identities in the mouse ageing MERFISH dataset. Macro-F1 is shown for each method. BLAIP was adapted by LoRA using 20 labelled cells per type, supervised comparators used the same label budget, and general-purpose language models were evaluated without task-specific fine-tuning. d, Reference and predicted spatial distributions of mature astrocytes in the same dataset, with cell-type-specific F1 scores. e, Row-normalized confusion matrices for BLAIP and the comparators in the four-primate cerebellum snRNA-seq evaluation after adaptation on human cells. Accuracy and macro-F1 are shown above each matrix. BG, Bergmann glia; GC, granule cells; GABA, GABAergic neurons; Astro, astrocytes; Oligo, oligodendrocytes; Micro, microglia.

**Supplementary Fig. 3.**
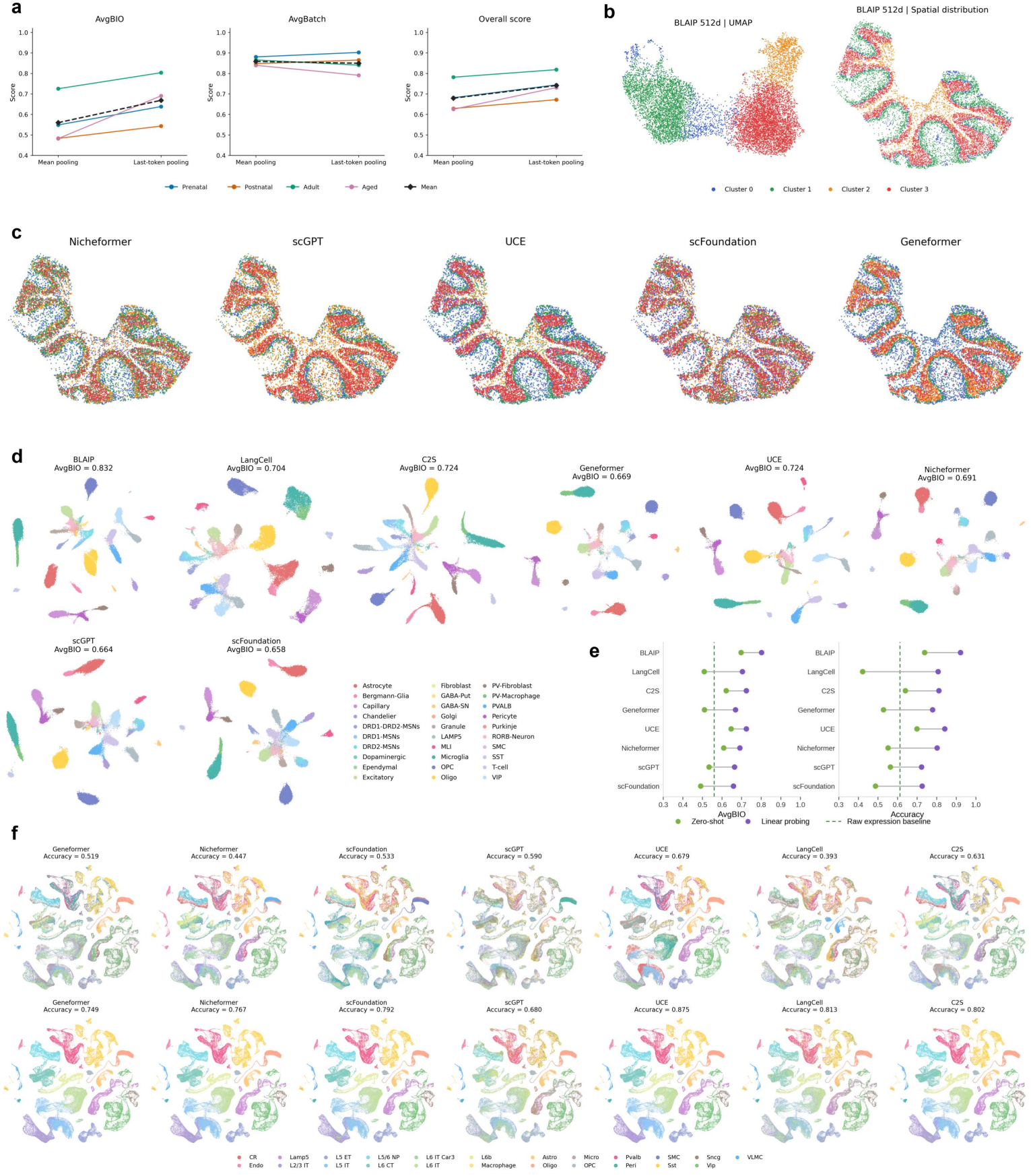
Pooling, dimensionality reduction and linear probing of cell representations. a, Biological conservation (AvgBIO), batch correction (AvgBatch) and overall scores for mean-token and last-token pooling across four datasets. Coloured lines denote individual datasets, and the dashed black line denotes their mean. b, UMAP and spatial organization of four clusters derived from 512-dimensional BLAIP embeddings in the mouse cerebellum Slide-seqV2 dataset. Colours denote clusters. c, Spatial clustering obtained from the comparator embeddings in the same dataset. d, UMAPs after linear probing in the human PD snRNA-seq dataset, coloured by cell type. AvgBIO is shown for each method. e, AvgBIO and cell-type prediction accuracy for zero-shot embeddings and linear probing in the human PD snRNA-seq dataset. Dashed lines indicate the reference scores obtained from the original expression matrix. f, Cell-type predictions from zero-shot representations (top) and linear probing (bottom) for the comparators in the mouse MOp scRNA-seq dataset. Accuracy is shown above each UMAP.

**Supplementary Fig. 4.**
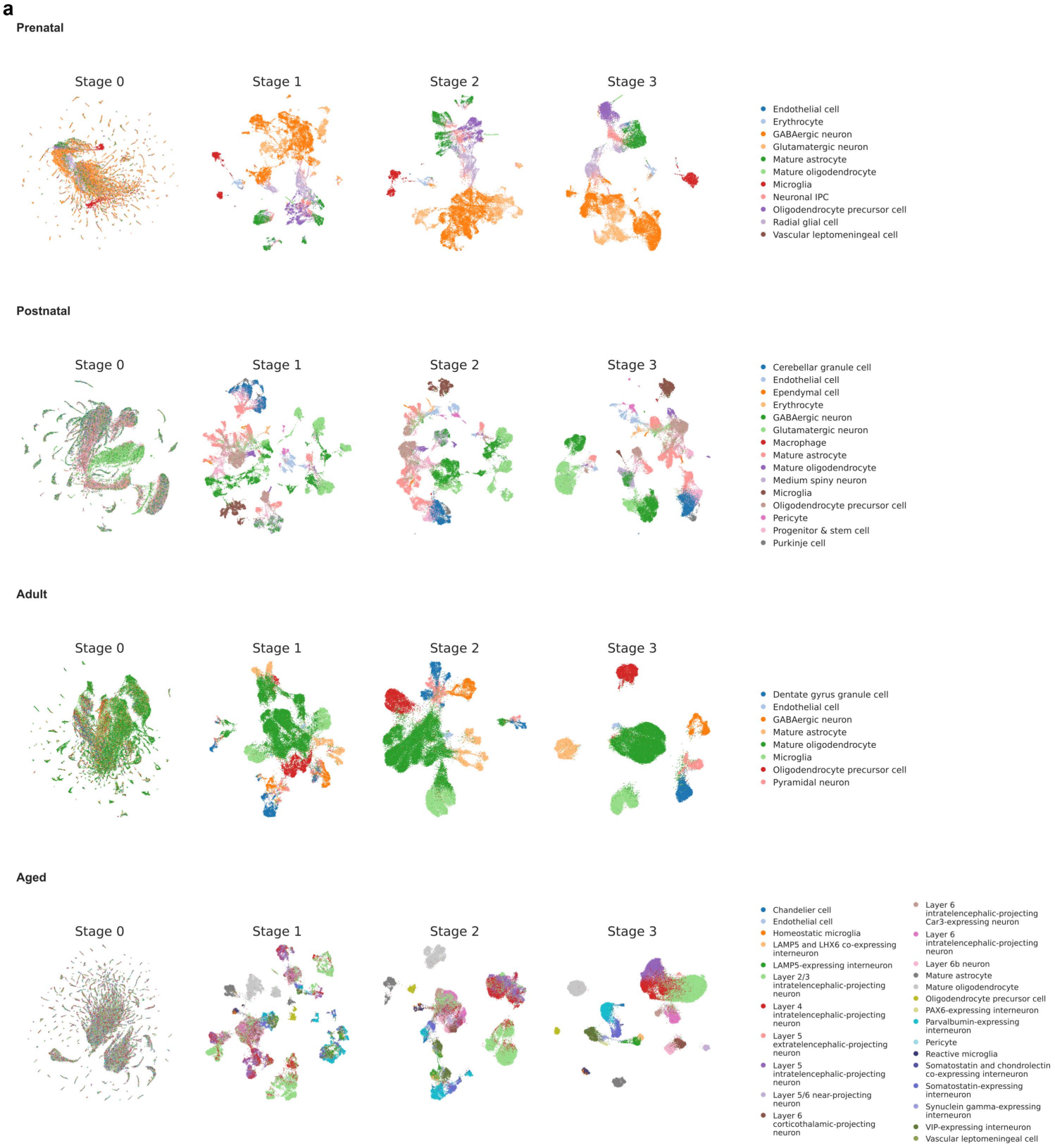
Effects of post-training stages on cell representations. a, UMAPs of cell embeddings at stage 0 and after the three successive post-training stages for the four indicated datasets. Stage 1 denotes cold-start SFT, stage 2 GSPO and stage 3 hybrid SFT. Colours denote reference cell types within each dataset.

**Supplementary Fig. 5.**
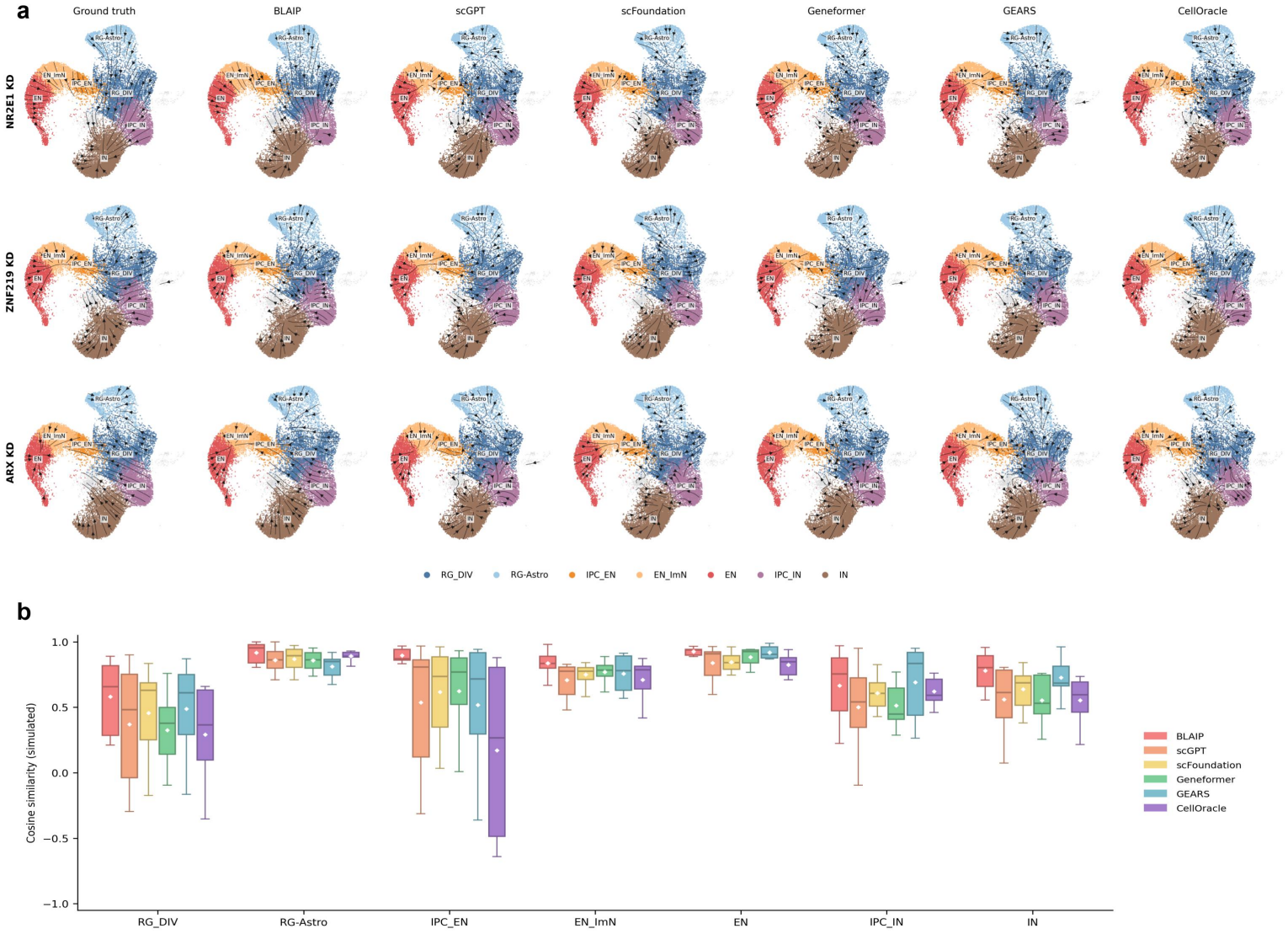
Perturbation-associated displacement at finer cell-type resolution. a, Reference and predicted cell-state displacement fields for *NR2E1*, *ZNF219* and *ARX* knockdown in the human fetal cortex CRISPRi Perturb-seq dataset. Columns compare the reference with BLAIP and the indicated methods. Colours denote the seven cell populations; arrows indicate displacement directions. b, Distributions of cosine similarity for the seven populations and the indicated prediction methods. The populations are shown using the labels in the figure: RG_DIV, RG-Astro, IPC_EN, EN_ImN, EN, IPC_IN and IN.

**Supplementary Fig. 6.**
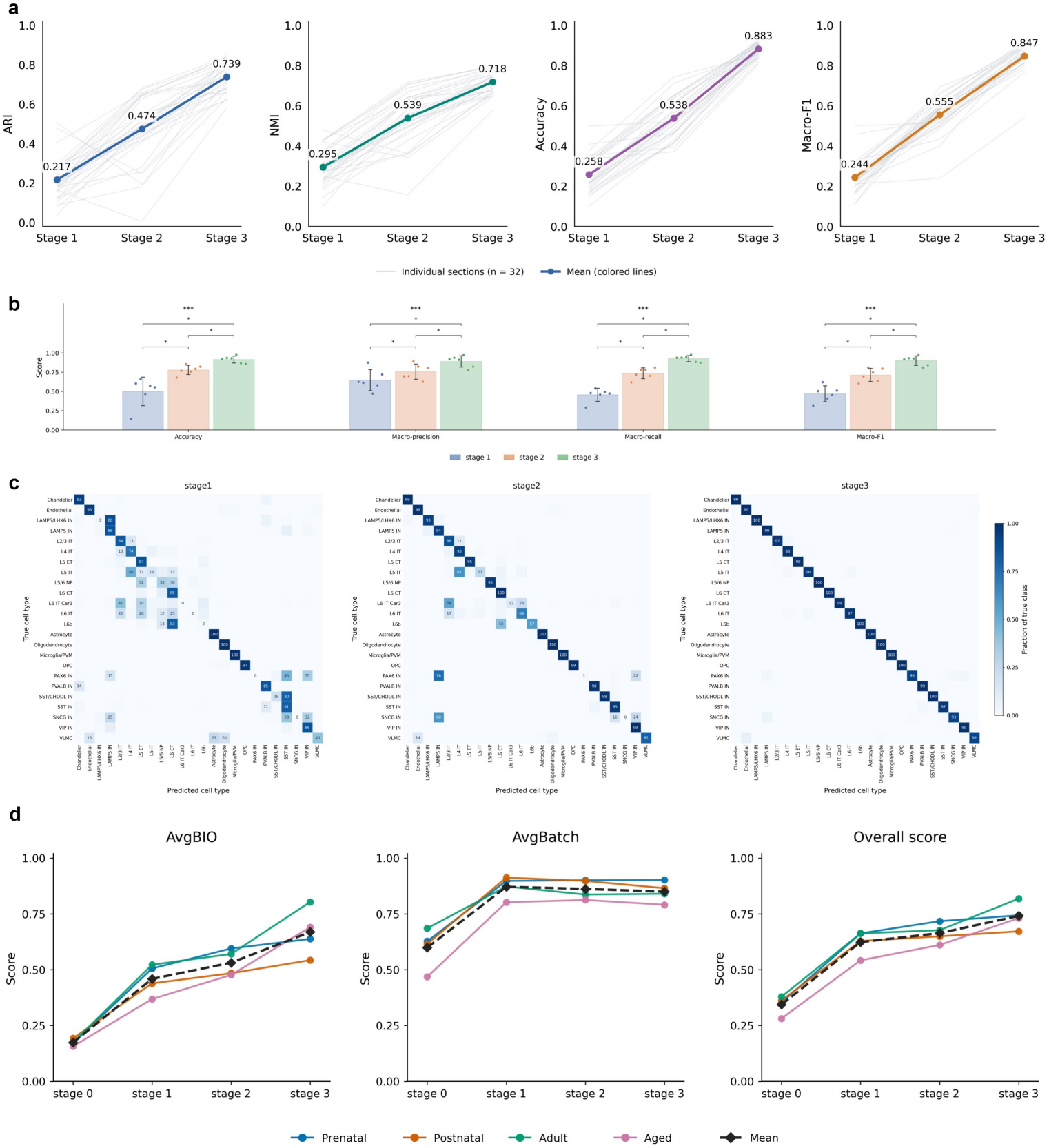
Ablation analysis of the three-stage post-training strategy. a, ARI, NMI, accuracy and macro-F1 after cold-start SFT (stage 1), GSPO (stage 2) and hybrid SFT (stage 3) in the marmoset cerebellum Stereo-seq dataset. Grey lines represent individual sections (n = 32); coloured lines and labelled points show section means. b, Accuracy, macro-precision, macro-recall and macro-F1 for cell-type annotation after each of the three post-training stages. Each point represents one dataset. Bars and error bars indicate means± s.d. across datasets. Bracketed comparisons used two-sided Wilcoxon signed-rank tests paired by dataset. c, Row-normalized cell-type confusion matrices for the human S1 snRNA-seq dataset after each of the three post-training stages. Rows denote reference cell types and columns denote predicted cell types. d, AvgBIO, AvgBatch and overall embedding scores before domain-specific post-training (stage 0; Llama 3.1 8B Base) and after each of the three post-training stages. Coloured lines denote the four evaluated datasets; the dashed black line denotes the mean across datasets.

**Supplementary Fig. 7.**
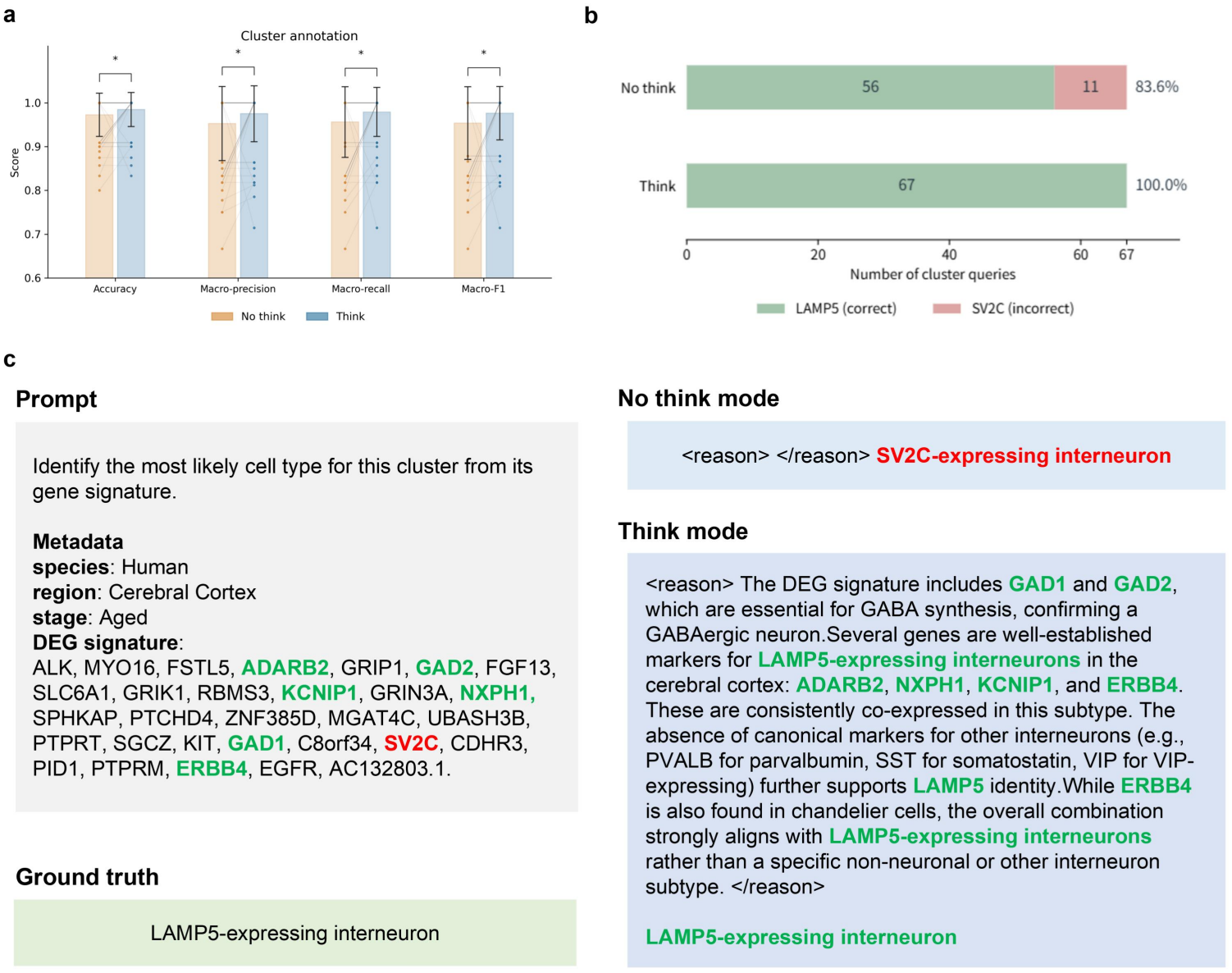
Cluster annotation with direct and reasoning-format responses. a, Accuracy, macro-precision, macro-recall and macro-F1 in fast mode (No think) and thinking mode (Think). Bars and error bars indicate means±s.d.; points show evaluation observations, and asterisks indicate Wilcoxon comparisons. b, Predictions for 67 queries with *LAMP5*-expressing interneurons as the reference identity. Fast mode correctly annotated 56 queries (83.6%) and assigned 11 to *SV2C*-expressing interneurons; thinking mode correctly annotated all 67 queries (100%). c, An example prompt containing species, brain region, life stage and a differentially expressed gene signature, together with the reference label and the responses in both modes. The thinking-mode response links input genes to a *LAMP5*-expressing interneuron identity. The displayed explanation is model-generated.

