## Supplemental Table 1-2 for "BLAIP: A transferable brain language model for atlas interpretation and prediction"

### Supplementary Table 1. MAPbrain-126M source inventory

MAPbrain-126M comprise 75 sources and 489 file records.

| Dataset and reference | Species | Assay | Files | Profiles |
| --- | --- | --- | --- | --- |
| Human adult brain cell atlas<br>Siletti et al. (2023) | Human | snRNA-seq | 2 | 3,369,219 |
| Human adult cortex SMART-seq<br>Hodge et al. (2019) | Human | snRNA-seq | 1 | 47,432 |
| Macaque adult cortical regulation<br>Lei et al. (2022) | Crab-eating macaque | snRNA-seq, Stereo-seq | 3 | 372,143 |
| Human hippocampus snRNA-seq (anterior and posterior)<br>Ayhan et al. (2021) | Human | snRNA-seq | 1 | 129,905 |
| Primate hippocampus and entorhinal cortex<br>Franjic et al. (2022) | Human, Rhesus macaque | snRNA-seq | 2 | 255,165 |
| Macaque hippocampus scRNA-seq<br>Hao et al. (2022) | Crab-eating macaque | scRNA-seq | 1 | 207,785 |
| Adult rhesus macaque brain atlas<br>Chiou et al. (2023) | Rhesus macaque | snRNA-seq | 1 | 2,583,967 |
| Primate amygdala subdivisions<br>Totty et al. (2025) | Human, Macaque, Baboon | snRNA-seq | 3 | 130,919 |
| Marmoset brain astrocytes across ages<br>Schroeder et al. (2025) | Marmoset | snRNA-seq | 1 | 881,832 |
| Primate basal ganglia (HMBA)<br>Johansen et al. (2025, preprint) | Human, Macaque, Marmoset | snRNA-seq (multiome) | 3 | 1,896,133 |
| Primate cerebellar cortex<br>Hao et al. (2024) | Macaque, Marmoset | snRNA-seq, Stereo-seq | 130 | 18,556,809 |
| Human childhood cerebellum<br>Ament et al. (2023) | Human | snRNA-seq | 1 | 136,209 |
| Marmoset claustrum snRNA-seq<br>Lei et al. (2025) | Marmoset | snRNA-seq | 1 | 109,386 |
| Comparative primate cortex<br>Jorstad et al. (2023) | Human, Chimpanzee, Gorilla, Rhesus macaque, Marmoset | snRNA-seq | 5 | 574,156 |
| Human developing cortex (arealization)<br>Bhaduri et al. (2021) | Human | scRNA-seq | 1 | 3,088,623 |
| Macaque cortical cell types<br>Chen et al. (2023) | Crab-eating macaque | Stereo-seq, snRNA-seq | 117 | 35,507,784 |
| Human cortical layers MERFISH<br>Qian et al. (2025) | Human | MERFISH | 5 | 18,321,768 |
| Human developing cerebellum<br>Aldinger et al. (2021) | Human | snRNA-seq | 1 | 69,174 |
| Human developing cerebellum<br>Sepp et al. (2024) | Human | snRNA-seq | 1 | 180,956 |
| Human developing cerebellum and germinal zones<br>Zhong et al. (2023) | Human | scRNA-seq | 1 | 70,036 |
| Human developing cerebral cortex<br>Trevino et al. (2021) | Human | scRNA-seq | 1 | 57,868 |
| Macaque developing inhibitory neurons<br>Schmitz et al. (2022) | Macaque | scRNA-seq | 1 | 109,111 |
| Human developing cortex and ganglionic eminence<br>Nowakowski et al. (2017) | Human | scRNA-seq | 1 | 3,025 |
| Primate developing cortex and neural progenitors<br>Liu et al. (2025) | Human, Macaque | scRNA-seq, snRNA-seq, multiome RNA | 3 | 132,204 |
| Human developing cortex multiome<br>Zhu et al. (2023) | Human | snRNA-seq (multiome) | 1 | 45,549 |
| Human developing hippocampus MERFISH<br>Heffel et al. (2024) | Human | MERFISH | 1 | 50,374 |
| Human developing hippocampus scRNA-seq<br>Zhong et al. (2020) | Human | scRNA-seq | 1 | 30,416 |
| Primate developing hypothalamus<br>Chen et al. (2025) | Human, Macaque | scRNA-seq | 2 | 221,013 |
| Human developing hypothalamus scRNA-seq<br>Herb et al. (2023) | Human | scRNA-seq | 1 | 155,183 |
| Human developing midbrain scRNA-seq<br>La Manno et al. (2016) | Human | scRNA-seq | 1 | 1,977 |
| Human developing neocortex<br>Wang et al. (2025) | Human | snRNA-seq (multiome), MERFISH | 2 | 636,358 |

| Dataset and reference | Species | Assay | Files | Profiles |
| --- | --- | --- | ---: | ---: |
| Marmoset developing neocortical neurons<br>Yuan et al. (2022) | Marmoset | snRNA-seq | 1 | 36,592 |
| Macaque developing telencephalon<br>Micali et al. (2023) | Rhesus macaque | scRNA-seq | 1 | 761,529 |
| Human developing thalamus<br>Kim et al. (2023) | Human | MERFISH, scRNA-seq, snRNA-seq | 2 | 1,097,385 |
| Human DLPFC Visium (spatialLIBD)<br>Maynard et al. (2021) | Human | Visium | 1 | 47,681 |
| Human Dup15q cortex and organoids<br>Perez et al. (2025) | Human | scRNA-seq, snRNA-seq, MERFISH | 3 | 558,619 |
| Human early forebrain<br>van Bruggen et al. (2022) | Human | scRNA-seq, scATAC-seq | 2 | 35,648 |
| Human embryonic organogenesis<br>Xu et al. (2023) | Human | scRNA-seq | 1 | 185,140 |
| Human fetal cerebrum and cerebellum<br>Cao et al. (2020) | Human | scRNA-seq | 1 | 88,574 |
| Human first-trimester brain scRNA-seq<br>Braun et al. (2023) | Human | scRNA-seq | 2 | 1,832,527 |
| Human first-trimester brain scATAC-seq<br>Mannens et al. (2025) | Human | scATAC-seq | 1 | 526,094 |
| Human frontal cortex CosMx (FFPE)<br>Bruker Spatial Biology | Human | CosMx 6K | 1 | 188,686 |
| Primate hippocampal cytoarchitecture<br>Fei et al. (2026) | Macaque, Marmoset | snRNA-seq, Stereo-seq | 101 | 1,840,002 |
| Human hippocampal glia across the lifespan<br>Su et al. (2022) | Human | snRNA-seq | 1 | 224,464 |
| Macaque hippocampal neurogenesis across the lifespan<br>Wang et al. (2022) | Rhesus macaque | snRNA-seq | 1 | 132,524 |
| Human hippocampal neurogenesis in ageing and Alzheimer’s disease<br>Disouky et al. (2026) | Human | snRNA-seq | 1 | 153,530 |
| Human hypothalamus (HYPOMAP)<br>Tadross et al. (2025) | Human | snRNA-seq, Visium | 2 | 519,410 |
| Human neocortex (interindividual variation)<br>Johansen et al. (2023) | Human | snRNA-seq | 1 | 379,330 |
| Primate interneuron development and migration<br>Feng et al. (2025) | Human, Macaque | scRNA-seq | 1 | 685,692 |
| Marmoset brain cell census<br>Krienen et al. (2023) | Marmoset | snRNA-seq | 11 | 2,028,411 |
| Human AD multiregion atlas<br>Liu et al. (2025) | Human | snRNA-seq, multiome RNA | 1 | 2,263,395 |
| Human neocortical areas and cell classes<br>Jorstad et al. (2023) | Human | snRNA-seq | 14 | 2,361,061 |
| Human AD resilience atlas<br>Dharshini et al. (2026) | Human | snRNA-seq, Xenium | 2 | 1,457,522 |
| Human neural organoid atlas<br>He et al. (2024) | Human | scRNA-seq, snRNA-seq | 1 | 1,920,454 |
| Human neuroepithelial cells and early radial glia<br>Eze et al. (2021) | Human | scRNA-seq | 1 | 45,156 |
| Human postnatal brain<br>Clarence et al. (2025) | Human | snRNA-seq (multiome) | 1 | 101,924 |
| Human prefrontal cortex across disorders<br>Fullard et al. (2025) | Human | snRNA-seq | 4 | 7,652,614 |
| Human lifespan prefrontal cortex<br>Jeffries et al. (2025) | Human | snRNA-seq, MERFISH | 3 | 698,266 |
| Human prefrontal cortex from gestation to adulthood<br>Herring et al. (2022) | Human | snRNA-seq | 1 | 205,409 |
| Human prenatal and postnatal cortex<br>Velmeshev et al. (2023) | Human | snATAC-seq, snRNA-seq | 3 | 1,703,651 |
| Human prenatal brain and cerebral organoids<br>Yu et al. (2025) | Human | scRNA-seq, snRNA-seq | 2 | 145,547 |
| Human developing cortex (primary tissue)<br>Bhaduri et al. (2020) | Human | scRNA-seq | 1 | 186,476 |
| Human primary motor cortex (Allen Institute)<br>Allen Institute | Human | snRNA-seq | 1 | 76,533 |
| Macaque primary visual cortex scRNA-seq<br>Wei et al. (2022) | Macaque | scRNA-seq | 1 | 133,454 |

| Dataset and reference | Species | Assay | Files | Profiles |
| --- | --- | --- | ---: | ---: |
| Macaque brain and spinal cord<br>Han et al. (2022) | Crab-eating macaque | scRNA-seq | 1 | 144,622 |
| Primate DLPFC snRNA-seq<br>Ma et al. (2022) | Human, Chimpanzee, Rhesus macaque, Marmoset | snRNA-seq | 4 | 610,719 |
| Primate interneuron repertoire<br>Krienen et al. (2020) | Human, Rhesus macaque, Marmoset | snRNA-seq | 3 | 186,301 |
| Human developing brain (regional specification)<br>Li et al. (2023) | Human | scRNA-seq | 1 | 228,047 |
| Macaque developmental brain RNA<br>Zhu et al. (2018) | Rhesus macaque | scRNA-seq, snRNA-seq | 1 | 113,274 |
| Seattle Alzheimer’s Disease Brain Cell Atlas (SEA-AD)<br>Gabitto et al. (2024) | Human | snRNA-seq, multiome RNA, MERFISH, Xenium | 4 | 6,203,018 |
| Human parietal and temporal cortex Xenium<br>Kotah et al. (2025) | Human | Xenium | 1 | 393,086 |
| Human temporal cortex across maturation<br>Steyn et al. (2024) | Human | snRNA-seq | 1 | 144,438 |
| Human temporal cortex MERFISH<br>Fang et al. (2022) | Human | MERFISH | 1 | 101,201 |
| Human early-life temporal lobe and germinal zones<br>Nascimento et al. (2024) | Human | snRNA-seq | 3 | 153,005 |
| Primate ventral pallidum snRNA-seq<br>Yang et al. (2024) | Macaque, Baboon | snRNA-seq | 2 | 107,266 |

### Supplementary Table 2. Evaluation datasets for Figs. 2–7

The table lists the datasets used in Figs. 2–7. Links in the Accession/URL column led to the cited repository or publication.

| Dataset and reference | Species | Brain region | Assay | Reported count | Accession/URL | Fig. |
| --- | --- | --- | --- | --- | --- | --- |
| Marmoset cerebellum Stereo-seq (Hao et al., 2024) | Marmoset | Cerebellum | Stereo-seq | 1,916,578 | CNP0003779 | Fig. 2 |
| Human DLPFC Visium (spatialLIBD; Maynard et al., 2021) | Human | DLPFC | Visium | 47,681 | spatialLIBD | Fig. 2 |
| Human S1 snRNA-seq (Jorstad et al., 2023) | Human | Primary somatosensory cortex (S1) | snRNA-seq | 153,159 | CELLxGENE d17249d2-0e6e-4500-abb8-e6c93fa1ac6f | Fig. 3c,e |
| Human AD snRNA-seq (multiregion; Liu et al., 2025) | Human | AG, EC, HC, MTC, PFC, TH | snRNA-seq | 2,263,395 | syn52293442 | Fig. 3c |
| Macaque cerebellum snRNA-seq (Hao et al., 2024) | Macaque | Cerebellum | snRNA-seq | 156,318 | CNGBdb CNP0005746; DOI 10.1126/science.ado3927 | Fig. 3c |
| Human prefrontal cortex MERFISH (Jeffries et al., 2025) | Human | Prefrontal cortex | MERFISH | 191,475 | SomaMut; dbGaP phs003445.v1.p1 | Fig. 3d |
| Human parietal/temporal cortex Xenium (Kotah et al., 2025) | Human | SPG, STG | Xenium | 393,086 | 10.5281/zenodo.15425563 | Fig. 3d |
| Human frontal cortex CosMx (FFPE; Bruker Spatial Biology) | Human | Frontal cortex | CosMx 6K | 188,686 | Bruker Spatial Biology, Human Frontal Cortex FFPE Dataset | Fig. 3d |
| Human ALS multiome RNA (Ruf et al., 2026) | Human | Motor cortex | multiome RNA | 174,552 | 10.5281/zenodo.18370646; EGA EGAS50000001562 (raw) | Fig. 3f–g,j–m |
| Mouse ageing MERFISH and mouse ageing snRNA-seq (GSE207848) | Mouse | Brain; cortical and striatal regions | MERFISH and snRNA-seq | 32,792 | CELLxGENE 31937775-0602-4e52-a799-b6acdd2bac2e | Fig. 3h–i; Fig. 5c–d |
| Four-primate cerebellum snRNA-seq (multiome RNA; GSE322785) | Human, chimpanzee, rhesus macaque, marmoset | Cerebellum | multiome RNA | 2,014 | GSE322785 | Fig. 3n |
| Macaque developing hypothalamus scRNA-seq (Chen et al., 2025) | Macaque | Hypothalamus | scRNA-seq | 25,847 | DOI 10.1016/j.devcel.2025.03.009 | Fig. 4b |
| Macaque developmental brain RNA (Zhu et al., 2018) | Rhesus macaque | Multiple brain regions | scRNA-seq and snRNA-seq | 113,274 | PsychENCODE | Fig. 4b |
| Human hippocampus snRNA-seq (Ayhan et al., 2021) | Human | Hippocampus | snRNA-seq | 129,905 | GSE160189 | Fig. 4b |
| Human AD resilience snRNA-seq (Dharshini et al., 2026) | Human | Neocortex | snRNA-seq | 424,528 | CELLxGENE 0d35c0fd-ef0b-4b70-bce6-645a4660e5fa | Fig. 4b |
| Mouse cerebellum Slide-seqV2 (SCP948) | Mouse | Cerebellum | Slide-seqV2 | 11,626 | SCP948 | Fig. 4c–g |
| Human PD snRNA-seq (Menon et al., 2026) | Human | CBL, CING, MTG, PUT, SN | snRNA-seq (multiome RNA) | 49,017 | CELLxGENE 16876983-d454-43db-a8ec-77fafca9bf38 | Fig. 4h–i |
| Mouse MOp scRNA-seq | Mouse | Primary motor cortex (MOp) | 10x and SMART-seq | 406,187 | CELLxGENE ae1420fe-6630-46ed-8b3d-cc6056a66467 | Fig. 4j–k |
| Mouse hemibrain MERFISH (Zhang et al., 2023) | Mouse | Brain | MERFISH | 49,430 | CELLxGENE 0cca8620-8dee-45d0-aef5-23f032a5cf09 | Fig. 5e–f |
| Mouse hemibrain STARmap PLUS (well11; Shi et al., 2023) | Mouse | Brain | STARmap PLUS | 43,341 | SCP1830 | Fig. 5e–f |
| Mouse hemibrain CosMx | Mouse | Brain | CosMx | 48,180 | CosMx FFPE portal | Fig. 5e–f |
| Striatal interneuron snRNA-seq (human, chimpanzee and bat; GSE293075) | Human, chimpanzee and bat | Striatum | snRNA-seq | 9,878 | GSE293075 | Fig. 5g–k |
| Mouse cortex Perturb-seq (GSE249416) | Mouse | Cortex | Perturb-seq | 11,688 | GSE249416 | Fig. 6 |
| Human fetal cortex CRISPRi Perturb-seq (GSE284197) | Human | Fetal cortex | CRISPRi Perturb-seq | 5,070 | GSE284197 | Fig. 7 |
